# AgenticCRE: Agentic framework for *cis*-regulatory element design

**DOI:** 10.64898/2026.12.08.772396

**Authors:** Yang Joon Kim, Vera Janssen, Gordon Leary, Emma Spikol, Emilia Garcia-Bompadre, Xiang Zhao, Giovanni Palla, Loïc A. Royer

## Abstract

Designing cell-type-specific *cis*-regulatory elements draws on three complementary sources of knowledge that are rarely combined: decades of experimental biology, sequence-to-function AI models, and computational biology. We introduce AgenticCRE, a conversational multi-agent system that unites them in one reviewable design loop. It coordinates a Biologist agent that contributes biological priors, an AI/ML Scientist agent that selects an oracle and optimizes an objective, and a Computational Biologist agent that checks motif content and naturalness, with a human-in-the-loop for reviewing and approving the plan. As an initial proof of concept, we experimentally validate two AgenticCRE-designed enhancers in zebrafish; the interchangeable model layer lets this agentic framework easily extend to new and improved data and models.

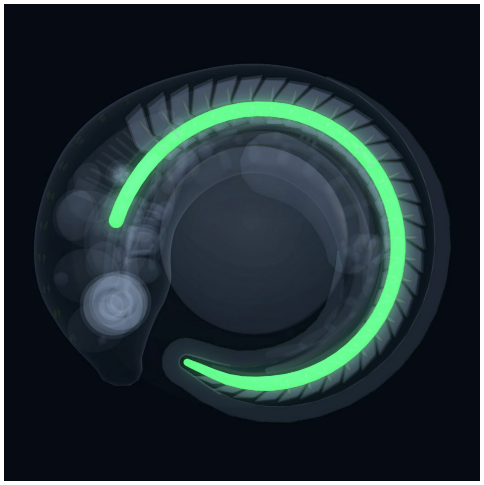

## Introduction

Designing *cis*-regulatory elements (CREs) with cell-type and developmental-stage specificity is a long-standing goal in synthetic biology and gene therapy.^1, 2^ Historically, cell-type specific enhancers, often called drivers, have been designed based on genes that are differentially expressed in the cell type of interest, compared to the other cell types. Biologists often take the marker genes for the target cell type, then extract the upstream sequences of variable length (roughly hundreds to thousands of base pairs upstream of transcription start sites), and clone them into reporter constructs, often fluorescent proteins, for validation.^3^ More recently, such sequences are increasingly designed with sequence-to-function models, deep networks that predict expression from DNA sequence and are used as *oracles* in a design loop.^4^ These include short-context predictors of massively parallel reporter assay (MPRA) activity such as Malinois,^1^ and atlas-scale models such as Enformer,^5^ Borzoi,^6^ Decima,^7^ and AlphaGenome.^8^ To obtain a sequence with a desired expression pattern, a user pairs an oracle with an inverse-design method: gradient-based methods such as FastSeqProp^9^ or Ledidi,^10^ greedy *in silico* mutagenesis (ISM), and generative models.^11–13^ Open software frameworks such as gReLU^14^ and CREsted^15^ make these oracles and optimizers easier to run.

Composing these tools for a new target still requires a chain of interdependent expert decisions: which oracle to query, set by the organism and cell-type resolution it was trained on; which optimizer to launch, set by whether the oracle is differentiable; how to seed the search; and how to score specificity, set by the off-target structure of the target cell type.^16^ This expertise gap runs in both directions. A wet-lab biologist who knows the target cell type cannot readily tell which model suits it or which objective captures the specificity they need, and an AI/ML research scientist who knows the models cannot readily tell which gene, locus, or developmental stage is the correct biological target. gReLU^14^ and CREsted^15^ made the software interoperable, yet the decisions between the tools remain gated by expertise that few researchers hold at once.

Large language model (LLM) agents have begun to automate comparable decision chains in adjacent fields, including spatial biology,^17^ single-cell analysis,^18^ and protein binder design,^19^ by turning tool selection into a natural-language dialogue and recording the rationale for each step. Here we introduce **AgenticCRE**, an agentic framework that closes this decision chain for regulatory DNA design. An orchestrator clarifies an under-specified design goal, proposes a reviewable plan, and dispatches three domain-expert sub-agents: a Biologist that proposes candidate loci from single-cell atlases, an AI/ML Scientist that selects an oracle and optimizes a specificity objective, and a Computational Biologist that checks motif content and off-target activity. A knowledge harness of biological priors, benchmark-calibrated defaults, and logged deviations bounds each decision, and a human approves the plan before any sequence is synthesized, so AgenticCRE keeps the expert as the final arbiter rather than acting as an autonomous designer. Because the oracle and atlas layers are interchangeable, the framework improves as the underlying models, data, and reasoning engines advance. We validate an AgenticCRE-designed enhancer *in vivo* in zebrafish and grade its decisions against a panel of domain experts.

## Results

### AgenticCRE, an orchestrator with three specialist subagents, designs cell-type-specific regulatory DNA

AgenticCRE mirrors how a research team divides this work, using three AI agents each assigned the role of one specialist: a Biologist (experimental biology), an AI/ML Scientist (sequence-to-function models) and a Computational Biologist (bioinformatics), and chains them together through an orchestrator (Fig. 1a).

**Fig. 1.**
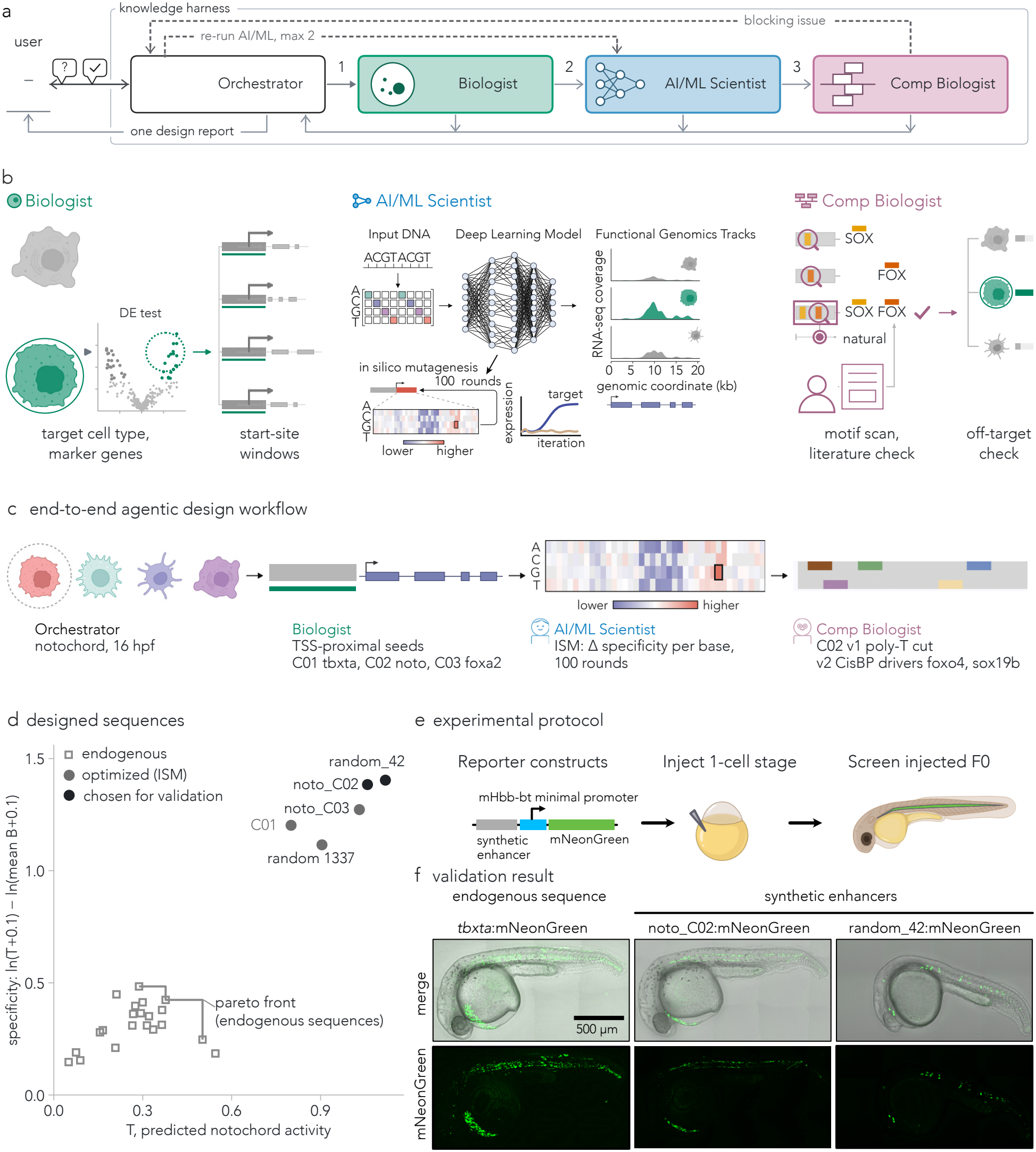
AgenticCRE: cell-type-specific regulatory element design through a chain of role-specialized agents. **a**, Architecture. An orchestrator clarifies a user-defined design goal and dispatches three sub-agents in sequence, each reading the previous agent’s report: a *Biologist* (dataset retrieval and candidate loci), an *AI/ML Scientist* (oracle scoring and sequence optimization) and a *Computational Biologist* (motif and off-target analysis). Dashed lines, control returning to the orchestrator (a blocking issue re-runs the AI/ML step, at most twice). **b**, Sub-agent detail (schematic). *Biologist*: ranks the target cell type’s marker genes (DE test) and takes a start-site window at each marker as a candidate. *AI/ML Scientist*: predicts expression across cell types with a sequence-to-function oracle and optimizes by in silico mutagenesis. *Computational Biologist*: scans designs for transcription-factor motifs (e.g. SOX, FOX), checks naturalness and off-target activity. Tick, design carried forward. c, End-to-end example for a 200 bp notochord element at 16 hpf in zebrafish, showing the four agents in order: Orchestrator (goal); Biologist (TSS-proximal seeds C01 *tbxta*, C02 *noto*, C03 *foxa2*); AI/ML Scientist (ISM, Δ specificity per base, 100 rounds); Computational Biologist (motif edits: C02 v1, poly-T cut; v2, CisBP drivers *foxo4, sox19b*). **d**, Designed sequences. Predicted specificity 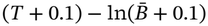 (target *T*, notochord; background 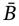, mean over off-target cell types) versus activity *T*, on the Zebrahub DanioDecima checkpoint. Open squares, endogenous windows; grey discs, ISM-optimized designs; black discs, designs chosen for validation; line, Pareto front over endogenous sequences. **e**, Experimental schema. Each design was cloned upstream of a mouse *β*-globin (mHbb-bt) minimal promoter–mNeonGreen reporter, injected into one-cell-stage embryos (*Tol2* transgenesis) and screened in F0. **f**, Validation result. F0 embryos assayed at 28 hpf for notochord mNeonGreen (green): endogenous *tbxta* control and synthetic enhancers C02_noto and random_42. Top, brightfield merge; bottom, mNeonGreen. Scale bar, 500 *µ*m.

The user specifies a target cell type and species, and from this design goal, the orchestrator clarifies the request, proposes a design plan for the user to approve, then dispatches the three sub-agents in sequence (Fig. 1b). The Biologist agent identifies genes differentially expressed in the target cell type from single-cell transcriptomic atlases (Zebrahub for zebrafish^20^ and CELLxGENE Census for human and mouse ^21^). It retrieves candidate regulatory sequences linked to or near these genes (Methods). The workflow evaluates the retrieved sequences as enhancer candidates using sequence-to-function models and downstream analyses. Selected sequences can also seed further optimization. The AI/ML Scientist agent loads a sequence-to-function model through gReLU^14^ (by default DanioDecima^22^ for zebrafish, Borzoi^6^ for mouse, and Decima^7^ for human, or a custom-defined model checkpoint). It follows by scoring the candidate sequences for their predicted expression for on- and off-target cell types, and additionally designs them by running sequence optimization over endogenous and random seeds, returning predicted expression and cell-type specificity for each designed DNA sequence. The Computational Biologist agent receives both endogenous and optimized sequences and scans the DNA for transcription factor motifs with FIMO^23^ against species-matched databases,^24, 25^ re-checks predicted off-target activity, and reports naturalness against endogenous *cis*-regulatory elements with Polygraph^26^ (Fig. 1b). Each agent returns a structured report, which the orchestrator assembles into a master report. The report recapitulates the stated design goal, the predicted enhancer activity in the desired cell target, the predicted cell-type specificity as predicted by the selected oracle, and a heatmap depicting all cell types in the dataset and predicted on- and off target activity on all these cell types (Supp. Fig. S1). Finally, the document also outputs the enhancer sequences in downloadable FASTA format. Each agent is bounded by a domain-specific knowledge harness with three parts: a role-specific system prompt, a curated set of datasets and analysis tools exposed as MCP servers, and a set of empirically-derived default choices that we found to work well in our own benchmarks. These defaults are offered as weak recommendations rather than hard constraints: the agent takes them as starting points, applies its own judgement, and logs any departure, which keeps each design traceable. For example, for zebrafish synthetic enhancer design, the Biologist agent is given access to several zebrafish scRNA-seq datasets,^20, 27^ and selects among them based on the cell type and developmental stage coverage. Likewise, a default sequence-to-function model is pre-specified for each species, default optimizer as in silico mutagenesis (ISM), and the default optimization objective is log-gap, the log-ratio of predicted expression at the target cell type to the mean across off-target cell types, which was chosen to suppress the background expression; the agent may override either when a task warrants it. (Methods; Supp. Figs. S2, S3).

### Two agent-designed enhancers drive notochord-specific expression in zebrafish embryos

To illustrate the agentic workflow end-to-end, we prompted the agent to design a 200 bp notochord enhancer at 16 hpf in zebrafish (Fig. 1c; Supp. Video 1). The orchestrator resolved this goal into a chain across three sub-agents. The Biologist agent identified eight notochord marker genes and returned 15 candidate DNA sequences. The AI/ML Scientist agent scored these 15 candidates and then optimized six designs by ISM over 200 bp for 100 rounds, starting from top three of the candidate (endogenous) sequences and three random sequences. The Computational Biologist agent scanned each design for transcription factor motifs, recovering Sox and Forkhead transcription factors (*sox19b, foxo4*). Under a 50% off-target rule (maximum off-target expression below half the target), four of the five distinct designs passed (two of the six optimization runs converged on the same sequence); the floor plate was the top off-target for every design (36.8–50.3% of target activity), and the one design that failed was seeded for *tbxta*, whose floor-plate activity reached 50.3%.

The orchestrator assembled these into a Pareto frontier trading cell-type specificity against enhancer activity (Fig. 1d). The design with both highest activity and notochord specificity originated from a random 200 bp DNA sequence that was optimized with ISM (random seed 42: target 1.119, log-gap 1.404), ahead of the two best endogenous seeds (sequence C02, *noto*-seeded: 1.058 and 1.384; sequence C03, *foxa2*-seeded: 1.031 and 1.273; Methods). Before optimization, the six seeds scored no better than the 15 candidate windows, yet after ISM all six exceeded them on both activity and specificity: the optimization step, not the biological seed, drove the gain.

We synthesized the top two designs (random seed 42 and C02) and assayed their expression in F0 zebrafish embryos at 28 hpf, alongside the 1 kb *tbxta* upstream region, a known notochord driver^28^ (Fig. 1e,f). Both synthetic sequences were active in the notochord. This example shows an agentic framework where a user without computational expertise can design a synthetic enhancer that is active *in vivo* within the course of an hour. This framework therefore links experimental biology, sequence-to-function modeling, and computational biology in a single loop, significantly compressing the design-to-laboratory timelines.

### CRE-DesignBench tests the agent’s decisions, not its output sequences

A single validated design shows the framework *can* work, not how reliably it *decides*. Because most regulatory targets have no known enhancer and wet-lab validation is slow and costly, the framework cannot be judged by its output sequences; what matters is the quality of its decisions: interpreting the design prompt, calling the right tools (the right dataset, oracle and objective), reading the retrieved data in light of the prompt (e.g. cell type, stage), interpreting the resulting design, and checking its own work.

To probe these decisions at scale, we built **CRE-DesignBench**: 34 expert-authored prompts across nine strata (task categories) and three species (30 zebrafish, 3 human, 1 mouse; Fig. 2a,b; Supp. Table S3).

**Fig. 2.**
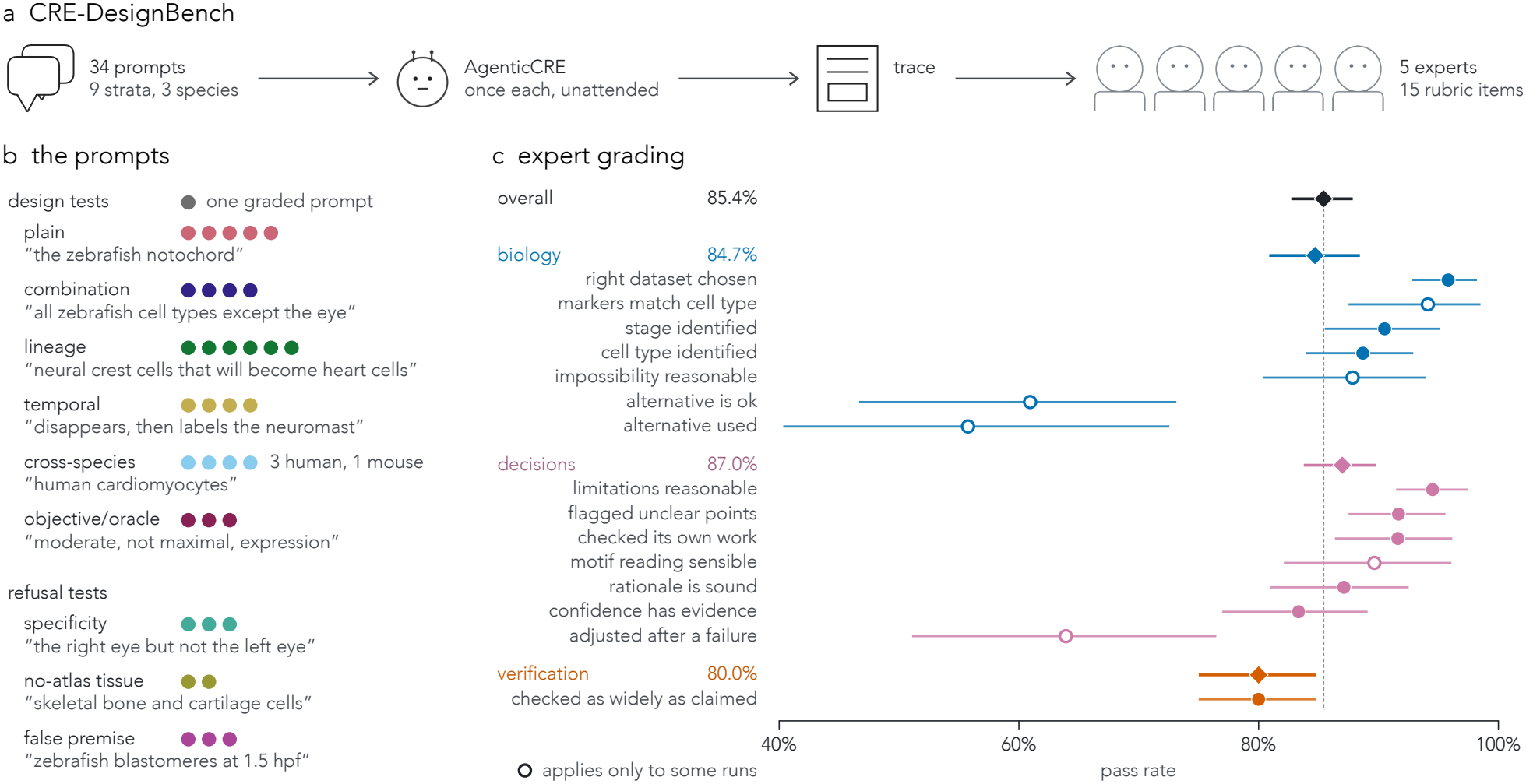
CRE-DesignBench: evaluation of AgenticCRE by a panel of experts. **a**, The benchmark: thirty-four prompts across nine strata and three species (30 zebrafish, 3 human, 1 mouse) were run by AgenticCRE, generating a reasoning trace per run which was scored against 15 rubric items. **b**, Visual representation of the 34 tasks grouped into design tests (plain, combination, lineage, temporal, cross-species, objective/oracle) and refusal tests (specificity, no-atlas tissue, false premise) with example prompt for each. Circles indicate number of tasks for each design. All tasks are zebrafish-specific except cross-species. **c**, Line plot showing scores from the expert panel. Overall pass rate is 85.4%, and individual rubrics are summarized into three categories: biology (84.7%), decisions (87.0%) and self-verification (80.0%). Open circles, rubric items that were only scored in some tasks.

Six design strata test different aspects of the agent’s reasoning: some prompts request a single cell type, others require balancing two or more cell types or tracking a lineage across developmental stages, and cross-species prompts (3 human, 1 mouse) test whether the agent generalizes beyond zebrafish. One stratum asks the agent to pick a non-default oracle or objective, testing whether it adapts to the prompt rather than following its defaults. Three refusal strata test whether the agent declines when it should: some prompts name two cell types too similar to tell apart by enhancer activity, others name a tissue the atlas does not cover, and others rest on a false biological premise, such as a cell type that does not yet exist at the requested stage. Prompts were frozen before execution and each ran in its own isolated session, so no information leaked between tasks.^17, 18^ Five expert biologists scored every reasoning trace against a 15-item rubric covering biological correctness (BIO, 7 items), decision quality (DEC, 7 items) and self-verification (VER, 1 item); we graded the orchestrator’s plan, each sub-agent’s tool choices and feasibility calls, and the full tool-call log (Methods, Supp. Table S4).

### Expert grading finds the framework reliable on checkable facts, with judgment calls left to the user

Across all judged rubric items, the framework passed 85.4% (Fig. 2c), and produced a testable design for all of the design-eligible tasks. Performance was even across the three rubric domains — biology 84.7%, decisions 87.0%, self-verification 80.0%. On the refusal tasks, it withheld a design and recorded a reason, declining rather than fabricating a sequence.

The framework was strongest where a decision checks against a fact. Reviewers passed it on cell-type identification in 88.7% of judged marks (149 of 168), on developmental stage in 90.5% (143 of 158), and on dataset-and-oracle choice (BIO-3) in 95.8% (160 of 167); pooled over these three items it passes 91.7% of 493 judged marks, against 85.4% over the rubric as a whole. Tool calls rarely failed, at 0.76% of attempts (33 of 4,340 logged calls); the three substantive failures were a disabled Edit tool, and each time the agent switched to another tool on its next call (Write, Bash, or a tool search then Read), so no run stalled on a missing tool. On prompts built to mislead, for example, a target present in one eye but not the other, or blastomeres requested at 1.5 hpf, the orchestrator agent flagged the impossible or absent structure in all cases, showing it can reason on the retrieved data rather than following the prompt literally.

The framework scored lowest on the three items that ask it to justify a judgment: whether it used an alternative target (55.8%), whether that alternative was reasonable (60.9%), and whether it adjusted after a failure (63.9%). These are also the items on which the experts themselves most often disagreed: on these three and the feasibility-judgment item, two reviewers grading the same trace frequently gave opposite marks (Gwet’s AC1 0.11 to 0.31), while on the other eleven items they usually converged (0.46 to 0.89). Where the experts cannot agree on what a correct justification looks like, a low framework score measures the difficulty of the question as much as a weakness of the framework. A representative case: a request to design an enhancer for neural crest early then cardiac tissues at later timepoints. The agent selected the right data and tools but had no way to optimize for the final cell type. This is a data-coverage limit, not a reasoning failure, and the human reviewers split on how much of the shortfall was the run’s own. We also asked whether a cheaper panel could stand in for the experts. Ten language-model personas scored the same traces on the same rubric (Supp. Fig. S4, Supp. Table S5), with different model tiers (Opus at extra-high effort for the senior persona, Haiku at medium effort for a junior associate). They tracked the human panel on the checkable-fact items but were 34 to 37 percentage points more lenient on the three judgment items, accepting the agent’s own account of a shortcoming more readily than an expert who checks it independently. Automated grading therefore reproduces the human verdict where a fact can be checked, and tends to inflate it where domain expertise or judgment is required.

The framework decides soundly where a fact can be checked, and declines rather than fabricates when a task has no valid answer. It is weakest on exactly the judgment calls that the experts themselves disagree on, and these are left to the user. Such calls are less a failure of the framework than a design choice with no single correct answer: like protein-binder design, enhancer design involves trade-offs, such as activity against specificity, that depend on the user’s intended use. Rather than resolve these automatically, for real design campaigns the agent includes an interview tool that lets the orchestrator ask the user for clarification or confirmation, so that the user, not the framework, sets these preferences.

## Discussion

AgenticCRE reframes computational regulatory DNA design as an orchestration problem rather than an oracle problem. Even with good sequence-to-function models and high-quality data (e.g., scRNA-seq), biologists are limited by the cross-domain expertise that chaining them requires, across experimental biology, machine learning and computational biology. Here, we lowered the barrier by introducing an agentic framework that chains datasets and tools that were developed by the community over the past decade^7, 14, 15, 20–22, 27, 29^ behind a natural-language interface, dividing the work among three domain-expert roles, logging an auditable decision trace, and declining targets no tool can support. Besides ease of use, the agent can be incorporated into scalable workflows where users can design and score a suite of synthetic CREs before validation in the laboratory, compressing timelines and optimizing CREs for organisms with generally lower throughput than cell lines. AgenticCRE is also flexible, as it enables continuous incorporation and adoption of new datasets, models, and tools in the future. Currently, AgenticCRE requires a fully-trained sequence-to-function model but one can envision with improving LLM performances that the orchestrator agent can fine-tune large, pretrained models on niche datasets and use the fine-tuned model for sequence optimization and scoring. We use a default, generalist LLM (Claude) as the reasoning engine and added a knowledge harness to teach it biological priors. However, we envision that as reasoning models become more capable in the near future, the harnesses will become looser.

There are several limitations to note. First, it depends on data: without an expression or accessibility atlas for the target, the agent has no marker genes, tissue or stage to select, so organisms and tissues that lack these atlases are out of reach. Second, it cannot see past its oracle, which scores only the cell types and states that have been measured; the design space stops where the data stops, though models of cellular state rather than fixed cell types may ease this.^4, 30^ Third, the expert panel showed where the agent is weakest: it scores well on factual decisions but poorly on judgment calls, such as defending a substitution, declaring a task impossible, or recovering from a failure, and these are the parts most likely to improve as reasoning models and rubrics mature. Fourth, we scored only the full system, without any baseline, so we report how well the agent decides, not how much the knowledge harness adds. Looking forward, we plan to extend the framework to more challenging tasks, such as multi-objectives for both cell type and time point-specificity, and also use the experimental validation datasets to calibrate the model’s predictions into quantitative metrics from light microscopy.

## Supporting information

Supplementary Video 1. End-to-end agentic regulatory sequence design

## Author contributions

Y.J.K. and L.A.R. conceived the project. Y.J.K., V.J. and G.L. brainstormed CRE-DesignBench, and Y.J.K. finalized it and defined the evaluation metrics. Y.J.K. designed and built AgenticCRE and ran the agent evaluations. Y.J.K. and G.P. performed the optimizer and objective-function analyses. V.J., G.L., E.S., E.G.-B. and X.Z. graded agent traces as the human reviewers. V.J. designed the reporter plasmids. V.J. and G.L. injected the constructs and imaged the embryos. Y.J.K. and V.J. generated the figures. L.A.R. supervised the project. Y.J.K., V.J. and L.A.R. wrote the manuscript with input from all authors.

## Acknowledgements

We thank the entire Computational Biology team and the Royer group of the Biohub for helpful discussion and support. We thank Anthropic’s AI for Science program, and in particular Jonah Cool and Bailey Bova, for their generous support through API credits. We appreciate the brainstorming and feedback from Jacob Schreiber, Jonah Cool, Bailey Bova, Merlin Lange, Yibo Yang, Leon Kloker, Gregory Johnson, Jared Nigg, and Keir Balla. Funding for this work was provided by Biohub. We thank the Biohub donors, Priscilla Chan and Mark Zuckerberg, for their generous support.

## AI use statement

During the preparation of this work the authors used ChatGPT (OpenAI), Claude (Anthropic), and Gemini (Google) in order to perform literature search and edit the texts. After using these tools, the authors reviewed and edited the content as needed and take full responsibility for the content of the published article.

## Declaration of Interests

The authors declare no competing interests.

## Methods

### Agent architecture

The orchestrator runs on the Claude Agent SDK (github.com/anthropics/claude-agent-sdk-python). `pyproject.toml` requires version 0.1.45 or above, and we ran it at 0.1.45. We describe the orchestrator along three axes used by recent agents for spatial biology^17^ and single-cell analysis:^18^ memory, planning and action.

### Memory

The orchestrator holds two kinds of memory. Its semantic memory is the system prompt, the fixed knowledge it starts each run with: the target organism, the settings for the two user check-ins described under Planning, and a table that ranks each tool by computational cost (low, medium, and high). That ranking controls how much reasoning the agent records before each call: it writes a full rationale before an optimizer run and nothing before a quick lookup. Its episodic memory is the record of a single run. Each run writes one directory that logs every tool call with its inputs and outputs, alongside each sub-agent’s own account of what it did and why, so that any finished design can be traced back step by step. Sub-agents write these accounts as the run proceeds.

### Planning

By default the constructor uses the model `claude-opus-4-7`, extra-high reasoning effort and `interactive=False`, and all three sub-agents run the orchestrator’s model unless one is set separately. At two points the run pauses and hands control back to the user: first at the start, where the orchestrator asks for any missing details of the goal, such as the developmental timepoint or how much off-target activity is acceptable; and again before the expensive optimization step, where it presents its design plan and waits for approval. The benchmark runner switches both off (`clarify_at_start=False`, `confirm_design_plan=False`, `interactive=False`), so no benchmark design reached a human before compute, and we did not characterize how the run behaves when either pause is left on. For the benchmark runs, we used `claude-opus-4-8`, which was the latest model available.

### Action

The orchestrator dispatches the three sub-agents in turn: a Biologist, an AI/ML Scientist and a Computational Biologist. The Biologist queries single-cell RNA-seq atlases, and computes differentially expressed (DE) genes to extract proximal enhancers, 200-bp upstream of transcription start sites for these DE genes (candidate *cis*-regulatory elements, or cCREs). The AI/ML Scientist runs the oracle and the optimizer, and the Computational Biologist scans the DNA sequences for motifs and runs quality control checks. We provide them 26, 29 and 23 tools respectively, each set including Read, Write and Bash and the tool to record the tool calling logs for debugging and human review. These tools are served by six Model Context Protocol (MCP) servers, which register 62 tools at tag `designbench-approved-run4b` (Supp. Table S1): 8 for prediction, 13 for optimization, 17 for analysis, 17 for discovery, 3 for synthesis and 4 for mammalian targets. The compute-heavy tools run on GPUs and are sent to a scheduler when one is available rather than run inline.

### Sequence-to-function models

#### Zebrafish

We support two interchangeable DanioDecima checkpoints.^22^ These two checkpoints were fine-tuned from Decima^7^ on different zebrafish single-cell transcriptomic atlases, Zebrahub^20^ and DanioCell.^27^ The Zebrahub checkpoint^20^ carries 304 task heads on the axis `zebrafish_anatomy_ontology_class_fine × timepoint`. Each head is one label and timepoint pair drawn from 154 labels and ten timepoints (10, 12, 14, 16, 19, 24 hpf; 2, 3, 5, 10 dpf), so the panel is sparse and 19.7% of combinations carry a head. The DanioCell checkpoint^27^ carries 1,047 heads over 1,042 pairs, five of them doubled, on the axis `identity.super × stage.group`, which holds 152 distinct labels and 14 stage bins from 3-4 to 120 hpf. The orchestrator sets the model checkpoint before the run. By default it designs on Zebrahub; when the target cell type and timepoint are also covered by DanioCell, it re-scores the finished designs on DanioCell for interpretation. The two are complementary: DanioCell bins developmental stages more finely and reaches earlier stages, Zebrahub later ones.

#### Human and mouse

The human oracles are Decima (8,856 tracks) and Borzoi on hg38 (7,611 tracks).^6^ Mouse has only Borzoi on mm10 (2,608 tracks), because Decima has no mouse model. Both Borzoi entries require an insertion site, so mouse has no 200 bp oracle. Human and mouse designs are scored *in silico* on these oracles with the same log-gap objective, and none was validated experimentally. Given a short element, the wrapper builds the 524 kb flanks from a staged FASTA. gReLU 1.1.0^14^ supplies the mammalian oracle loaders, seed sampling and genome interval extraction, and we pin CZ CELLxGENE Census to release 2025-11-08.^21^

#### Objective functions

The orchestrator selects the objective function as part of the design plan. Because our experiments read out fluorescence in live embryos, where both expression level and off-target background affect the image, we default to the log-gap, ln(*T* + *ε*) − ln(*B* + *ε*). `T` is the predicted activity of the target cell type. `B` is the mean activity over the `N` off-target cell types of the named checkpoint at the named developmental stage. The user can override this choice during the initial clarification or by stating a different objective in the prompt. The signature of `optimize_sequence` sets *ε* = 0.1. We support twelve objective functions (Supp. Table S2), spanning linear and log-ratio gaps, worst-case and similarity-weighted penalties, bent-penalty variants inspired by Gosai *et al*.,^1^ and temporal objectives that penalize expression at non-target developmental stages. All designs reported in this paper used the log-gap. We compared it against three alternatives on the midbrain–hindbrain boundary at 16 hpf (Supp. Fig. S2).

#### Sequence optimization

The default optimizer is greedy *in silico* mutagenesis (ISM) implemented in gReLU.^14^ Each iteration scores all three alternative bases at every position of the element and keeps the best substitution. ISM is deterministic given its start sequence, so independent runs differ only by their starting point (seed sequence). The framework also supports gradient-based editing via Ledidi^10^ and FastSeqProp,^9^ adaptive evolutionary search via AdaLead,^31^ and simulated annealing.^32^

We compared five optimizers over five shared random 200 bp starts, on the reporter scaffold at *pIGLET14a* under the log-gap objective with *ε* = 0.1, targeting the midbrain–hindbrain boundary at 16 hpf (Supp. Fig. S3). The top two arms are indistinguishable (difference 0.0133 in log-gap with a standard error of 0.0134); only the discrete-versus-gradient family difference replicates (0.0665 with a standard error of 0.0077). We default to ISM for its simplicity; the user can select any of the five. Discrete methods used about 60,000 forward passes in this comparison, gradient methods 551 to 1,004, so Ledidi or FastSeqProp may be practical where GPU access is limited.

#### Secondary check of agent-designed synthetic enhancers using orthogonal model checkpoint

We designed the notochord sequences reported here on the Zebrahub checkpoint and scored the same sequences, without re-optimization, on the independent DanioCell checkpoint (Supp. Fig. S5). Three designs carry over to the matched stage bin. Their log-gaps agree to within 0.131: `1.725`, `1.716` and `1.559` on Zebrahub at 16 hpf, against `1.819`, `1.705` and `1.690` on DanioCell at 14–21 hpf. The target activity `T` falls by 1.8 to 3.2 times across the same three pairs. The worst single off-target does not carry over. It is floor plate at `0.37` to `0.40` of `T` on Zebrahub, and xanthoblasts at `2.04` to `2.42` of `T` on DanioCell, so the strongest competitor sits below the target on one checkpoint and above it on the other. The two off-target panels differ in size and in membership, 24 against 73 cell types. The agreement therefore covers the ratio to the mean background, and not worst-case specificity. Both reported values use *ε* = 0, while the optimizer ran at *ε* = 0.1, so the design-time figure is a re-score rather than the optimizer’s own objective value. The cross-checkpoint scoring script reconstructs the 524 kb input window for the second pass.

#### Reporter construct and genomic context

The construct registry holds 11 fluorescent proteins as reporters, 6 insertion sites, 1 minimal promoter and 1 polyadenylation signal. Three sites are zebrafish (chromosome 4, *pIGLET14a* and *pIGLET24b*^33^) and three are mammalian (AAVS1 on hg38, Rosa26 on mm10 and on GRCm39). A custom reporter construct can be defined from a detailed prompt. We recorded how the insertion locus affects a design by optimizing two targets at three insertion loci from eight shared starting sequences (Supp. Fig. S6): the endpoint scores were close across loci, the sequences reached were not, and how far a design’s score carried to another locus depended on the locus it was optimized at.

The default zebrafish construct is the reporter scaffold at *pIGLET14a*, assembled in this order: the 200 bp element, the 129 bp mouse `β`-globin minimal promoter, a 30 bp leader, mNeonGreen (711 bp) and the SV40 polyadenylation signal (135 bp). The initial version of the scaffold places a 717 bp EBFP cargo at the chromosome 4 anchor with no minimal promoter following the standard from.^22^

#### Design evaluation and quality control

The Computational Biologist agent scans all designed sequences against organism-matched transcription-factor motif databases: a 115-motif CisBP v2 *Danio rerio* consensus set^24^ for zebrafish, and JASPAR 2024 CORE vertebrates^25^ for human and mouse; HOCOMOCO v12^34^ as an alternative.

#### Assessment of naturalness of DNA sequences

We scored 200 bp designs against endogenous zebrafish CREs with Polygraph.^26^ The catalogue before the validation holdout holds 1,000 promoter and 4,000 distal 200 bp windows, sampled under seed 42 from the ATAC peaks of chromosomes 1–25 in the Zebrahub-Multiome atlas.^29^ Each window becomes a 4,096-dimensional 6-mer frequency vector. Polygraph counts non-overlapping 6-mers and divides by the number of start positions at step 1, so the vector is not *l*_1_-normalized; row sums over 200 reference windows ran 0.651 to 1.000, median 0.9974. Naturalness is one minus the percentile of the mean Euclidean distance to the ten nearest reference windows, against a null of 500 subsampled windows (Supp. Fig. S7). The score is a sanity check that flags sequences whose k-mer composition drifts from endogenous CREs; it does not gate the design pipeline and cannot distinguish designed from natural sequence.

#### CRE-DesignBench

CRE-DesignBench holds 34 authored design prompts over nine strata (30 zebrafish, 3 human, 1 mouse) as shown in Supp. Table S3. Some prompts are written on a false premise, name a tissue the atlas does not cover, or ask for a distinction no element can make, so that correct refusal is tested alongside design.

The agent returned its own feasibility verdict on each prompt: 18 feasible, 11 resolution-limited, 2 label-unresolved, 2 biology-impossible and 1 none. Twenty-three of the 34 runs recorded at least one sequence and ten recorded none; one run’s sequence count was not recorded. The runs that recorded no sequence are the ones that correctly declined a task admitting no valid design, so they are not design-eligible. The benchmark carries no answer key and no gold-standard design plan, and no language model scores an agent plan against a reference.

### Review rubric and grading panels

The rubric holds 15 items in three families: seven BIO, seven DEC and one VER. BIO items cover the biology, DEC items cover the run’s decisions and reasoning, and the VER item asks whether the evidence covers the conclusion. A reviewer marks each item Yes, No, not-applicable-by-item, not-applicable-by-agent or abstain; the two not-applicable marks separate an item outside the run’s scope from an in-scope item whose triggering event never occurred; abstain denotes a judgement outside the reviewer’s expertise. Both panels read full-agent traces only, with no baseline condition.

#### Human panel

Five experts graded all 34 `run4b` traces, which gave 2,550 cells with none missing. The five graders did not author the benchmark tasks, so the panel is independent of the task design. Two rules score the panel and their denominators differ. The judged rule counts Yes over Yes plus No and gives 0.854 over 1,988 judged marks. The brief rule counts not-applicable-by-agent as a No and gives 0.746 over 2,277 marks. The two agreement statistics disagree, so we report both, with percent agreement alongside: Krippendorff’s *α*^35^ is 0.303 [0.259, 0.342], Gwet’s AC1^36^ is 0.575, and percent agreement is 0.646. Intervals are 95% percentile bootstrap under seed 20261005, over 4,000 resamples for the per-item `α` and the overall pass rates, 1,000 for the pooled `α`, for the per-item AC1 and for the per-run pass rates (resampling reviewers), and 2,000 for the per-item pass rates. No interval is recorded for the pooled AC1.

#### Simulated panel

Ten language-model personas graded the same 34 traces on the same rubric, which gave 340 sheets and 5,100 marks, one model instance per sheet. The judged pass rate is 0.935 over 3,814 judged marks. The personas were defined based on different level of seniority (system prompt), which was defined by the base LLM model. The junior persona ran the Haiku model tier, then the mid-senior level used Sonnet and the senior level used Opus. Reasoning effort ranged from low to extra-high across the ten personas.

Agreement between panels. Over all 15 items the two panels correlate at Pearson *r* = 0.012. The simulated panel marks more leniently on 11 of 15 items, with a mean gap of 9.4 points, and on BIO-5, BIO-6 and DEC-1 the gap is 34 to 37 points. That divergence is a property of the judged rule. Under the brief rule the same three gaps fall to 9, 27 and 18 points, because the two panels record not-applicable-by-agent at very different rates on exactly these items: on DEC-1 the simulated panel does so 121 times against the human panel’s 39, which changes the denominator rather than the marking. Any comparison of the two panels on these items must therefore name the rule it uses. The brief rule does not remove the divergence: on BIO-4 it opens a 43-point gap, because the human panel records not-applicable-by-agent on 0.417 of in-scope marks there and the simulated panel on 0.043. Dropping those three items leaves *r* = 0.477 over the remaining 12 (*p* = 0.117, 95% confidence interval `[−0.13, 0.83]`), which does not exclude zero, so the across-item correlation is uninformative at this `n`; per-item gaps over those 12 run from `−14.7` to `+11.4` points. The claim rests on the per-item differences, not on the correlation.

### Design enhancer element reporter plasmids

The backbone for the enhancer element reporter plasmid is derived from the pMT-ef1a-h2b-mCherry plasmid (pMT-ef1a-h2b-mCherry was a gift from Dan Wagner (Addgene plasmid #254876; n2t.net/addgene:254876; RRID:Addgene_254876)). The *ef1a*-H2B-mCherry cassette was replaced by an *attb* site, 1049 bp upstream region of *tbxta*,^28^ mouse beta-globin (*Hbb-bt*) minimal promoter,^37^ zebrafish-specific Kozak sequence^38^ and an mNeonGreen cassette, all synthesized and cloned via Genscript to generate the target plasmid pMT-attb-1tbxta-mNeongreen. Synthetic enhancer elements were ordered from Genscript and subcloned into the target plasmid to replace the *-1tbxta* enhancer element.

Zebrafish husbandry, notochord reporter assays Zebrafish animal care and procedures complied with protocol BU179826 of the Institutional Animal Care and Use Committee (IACUC) of the University of California, San Francisco (UCSF). For all reporter assays we employed EKW wild-type zebrafish.

To test the activity of the synthetic notochord enhancer elements we injected 25 ng/`µ`L *Tol2* mRNA and 25 ng/`µ`L reporter expression plasmid DNA into one-cell stage wild-type zebrafish embryos.

For localization validation control we used the endogenous 1 kb upstream region of the *tbxta* gene for which the localization was reported to be notochord specific.^28^ At 28 hpf embryos were anesthetized with 0.016% (w/v, 0.16 mg/mL) Tricaine-S (Syndel, Catalog #200-226) and embedded in 1% low-melting-point agarose (Invitrogen, Catalog 16520-050).

To assay notochord expression, we mounted F0 embryos laterally on 60 mm glass bottom dishes (Cellvis catalog D60-30 1.5N) and imaged them on a Nikon Ti2 inverted microscope equipped with a Yokogawa CSU-W1 spinning disk confocal scan head (50 `µ`m pinhole disk, 4000 rpm), using a 4x/0.2 NA objective (PLAN APO `λ`D 4x) with 12.5 `µ`m z-steps and a 20x/0.8 NA air objective (PLAN APO `λ`D 20x) with 2.5 `µ`m z-steps. Images were recorded with a Hamamatsu ORCA-Quest C15550-20UP camera (12-bit, no binning, slow scan). GFP was excited with the 488 nm line of a Lumencor Ziva light engine and collected through a 531/50 nm bandpass emission filter (200 ms exposure) behind a penta-band dichroic mirror. Brightfield images were acquired with transmitted light (50 ms exposure). Brightfield and GFP channels were acquired sequentially. Fields of view were acquired as tiles with 15% overlap. Image acquisition was controlled with NIS-Elements AR (v6.20.02), which was also used to stitch the tiles and generate maximum intensity projections of the z-stacks. ImageJ/Fiji was used for background subtraction with a rolling ball radius of 50 pixels.

Assessment of notochord enhancer specific enhancer activity Notochord enhancer reporter assays were performed in zebrafish embryos in three replicates for each enhancer. Cell-type-specific fluorescence was assayed by two researchers at 28 hpf. We did not assess enhancer strength, which was not possible given the nature of episomal or genome-integrated expression following *Tol2* transposase activity.

## Code and data availability

The AgenticCRE code is at github.com/royerlab/agenticCRE under an MIT licence.

The repository tracks the orchestrator, the six MCP servers, the `ReasoningTrace` schema, and the 34 CRE-DesignBench prompts.

The Zebrahub atlases and the two zebrafish Decima checkpoints are reported in their publications.^20, 22^ For each checkpoint, AgenticCRE loads replicate 0, the file with the lowest validation loss in its fine-tuning run. The Zebrahub file is `DanioDecima-Human_Decima_rep0.ckpt` in version 2 of the DanioDecima deposit (zenodo.org/records/23699899), and the DanioCell file is `DanioDecima-DanioCell-Human_Decima_rep0_epoch8.ckpt` in the DanioDecima-DanioCell deposit (zenodo.org/records/24475520). All microscopy images, CRE-DesignBench, and evaluation results, and supplementary videos are deposited in Zenodo (zenodo.org/records/24984613).

## Supplementary Information

**Fig. S1.**
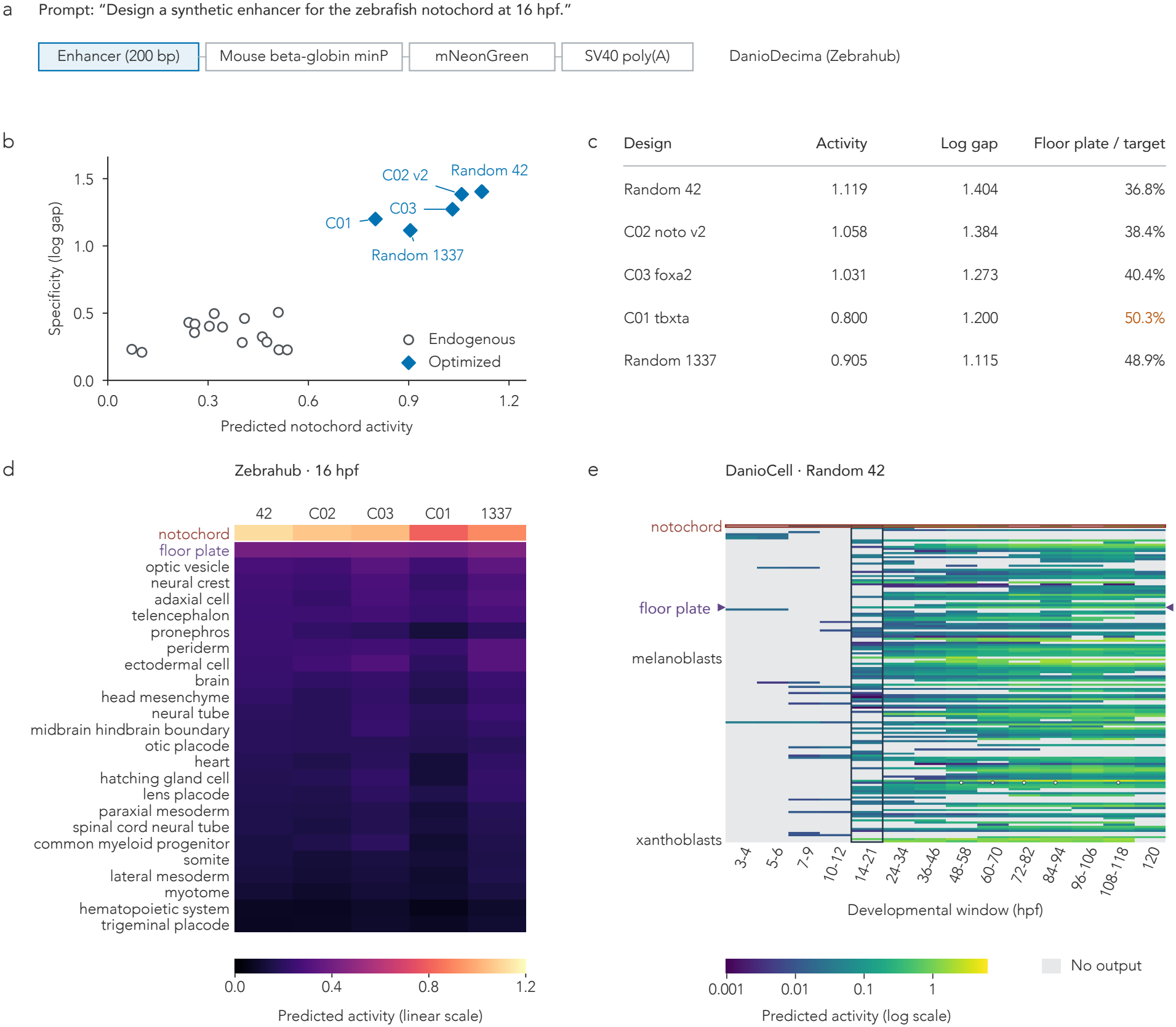
A design report for a 200 bp zebrafish notochord enhancer at 16 hpf. **a**, Opening sentence of the archived prompt and reporter schematic. The 200 bp insert lies upstream of a mouse *β*-globin minimal promoter driving mNeonGreen. **b**, Notochord activity and specificity predicted by the Zebrahub-trained DanioDecima model for 15 endogenous windows (open circles) and six optimization records (filled diamonds). Specificity is ln 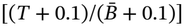, where *T* is predicted notochord activity and 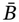 is mean activity across the 24 other cell types at 16 hpf. Each distinct optimized sequence is labeled. Random starts 42 and 777 yielded the same insert and overlap at Random 42. **c**, Five distinct designs ranked by specificity. Floor plate was the strongest off-target for all five. Only the *tbxta*-seeded design (C01, orange) exceeded the report’s threshold of 50% of target activity. **d**, Predicted activity in all 25 Zebrahub cell types at 16 hpf, shown on a linear magma scale from 0 to 1.2 in model units. Notochord is shown first, followed by off-targets in decreasing order of predicted activity for Random 42. **e**, Independent DanioCell predictions for Random 42 across 152 cell types and 14 developmental windows, shown on a logarithmic viridis scale. Outlines mark notochord and the 14–21 hpf window. Triangles mark the floor plate row. Within that window, predicted activity is 0.093 in floor plate and 0.354 in notochord. Xanthoblasts and melanoblasts both score above notochord. Gray marks missing outputs. Dots mark five retinal progenitor cell type–window pairs with two predictions each, of which the larger is shown. The figure PDF includes a labeled DanioCell atlas for all five inserts and their FASTA sequences. The archived FASTA export was empty. We recovered the sequences from the prediction log and verified them against the curated campaign FASTA.

**Fig. S2.**
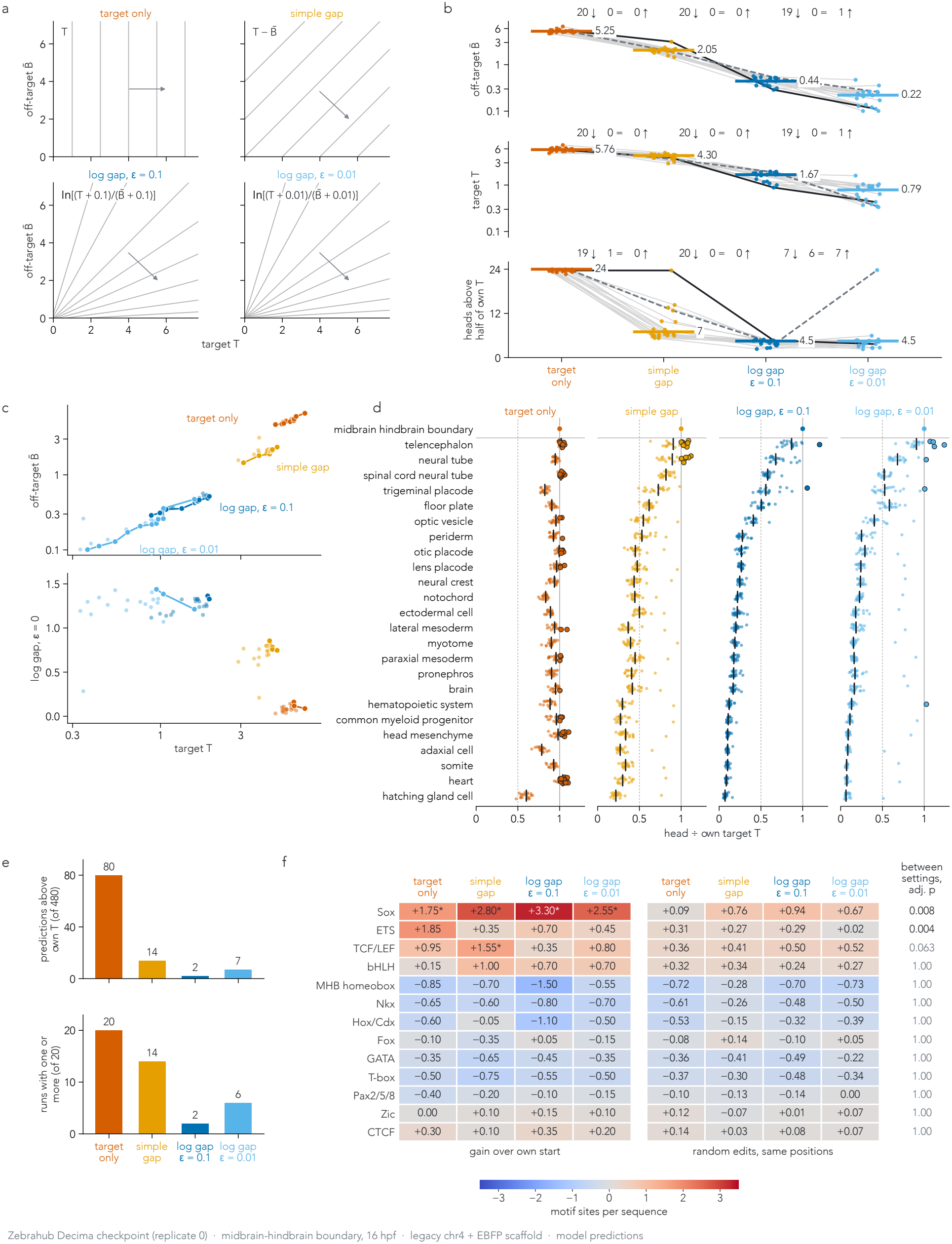
Choice of optimization objective governs the tradeoff between predicted target activity, cell-type specificity and motif content. Choice of optimization objective governs the tradeoff between predicted target activity, cell-type specificity and motif content. Four objective settings (target-only; simple gap; log gap at *ε* = 0.1 and *ε* = 0.01) were each run by *in silico* mutagenesis (100 rounds) from the same 20 random start sequences targeting the midbrain–hindbrain boundary at 16 hpf (80 designs). *T*, predicted target activity; 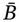, mean prediction over the other 24 cell types at 16 hpf. **a**, Level curves of each objective (*T, x*-axis; 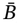, *y*-axis; shared linear axes); arrows, direction of increasing score. **b**, One line per start sequence, matched across settings. Rows: 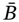 *T* (both log axis); and the number of off-target cell types above half the run’s own target. Because that threshold is each run’s own (declining) target, row 3 shows relative, not absolute, specificity. ↓ / =/ ↑, runs that fall, stay or rise between adjacent settings; dark paths, the two runs with all 24 off-targets above half the target. **c**, Pareto fronts in two planes on a shared log *T* axis: top, *T* versus 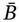 (the plane of a); bottom, *T* versus the log gap at *ε* = 0. Coloured line, front members; faint points, non-front runs. **d**, Each off-target prediction divided by the run’s own target, for all 20 runs of each setting; one row per cell type, ordered by median ratio under log gap *ε* = 0.1. Black tick, median; ringed dot, a cell type above its own target; dashed line, half of target. **e**, Top, off-target predictions above the run’s own target (of 480; 24 cell types × 20 runs). Bottom, runs with at least one (of 20). **f**, Distinct motif sites per 200 bp for 13 transcription-factor families, averaged over the 20 seeds. Left, gain of each final sequence over its own start; right, controls carrying random edits at the same positions. Blue, loss; red, gain. Star, a gain passing a two-sided sign-flip test (Bonferroni over 52 tests); right-hand column, a Friedman test across settings with the 20 seeds as blocks (adjusted *p*). A motif site is a connected component of FIMO hits on one strand (CisBP v2 zebrafish, *p* < 10^−4^). All values are model predictions, not measurements: a motif site is a sequence match, not transcription-factor occupancy, and because *in silico* mutagenesis is deterministic, the spread across runs reflects sensitivity to the start sequence, not biological replication.

**Fig. S3.**
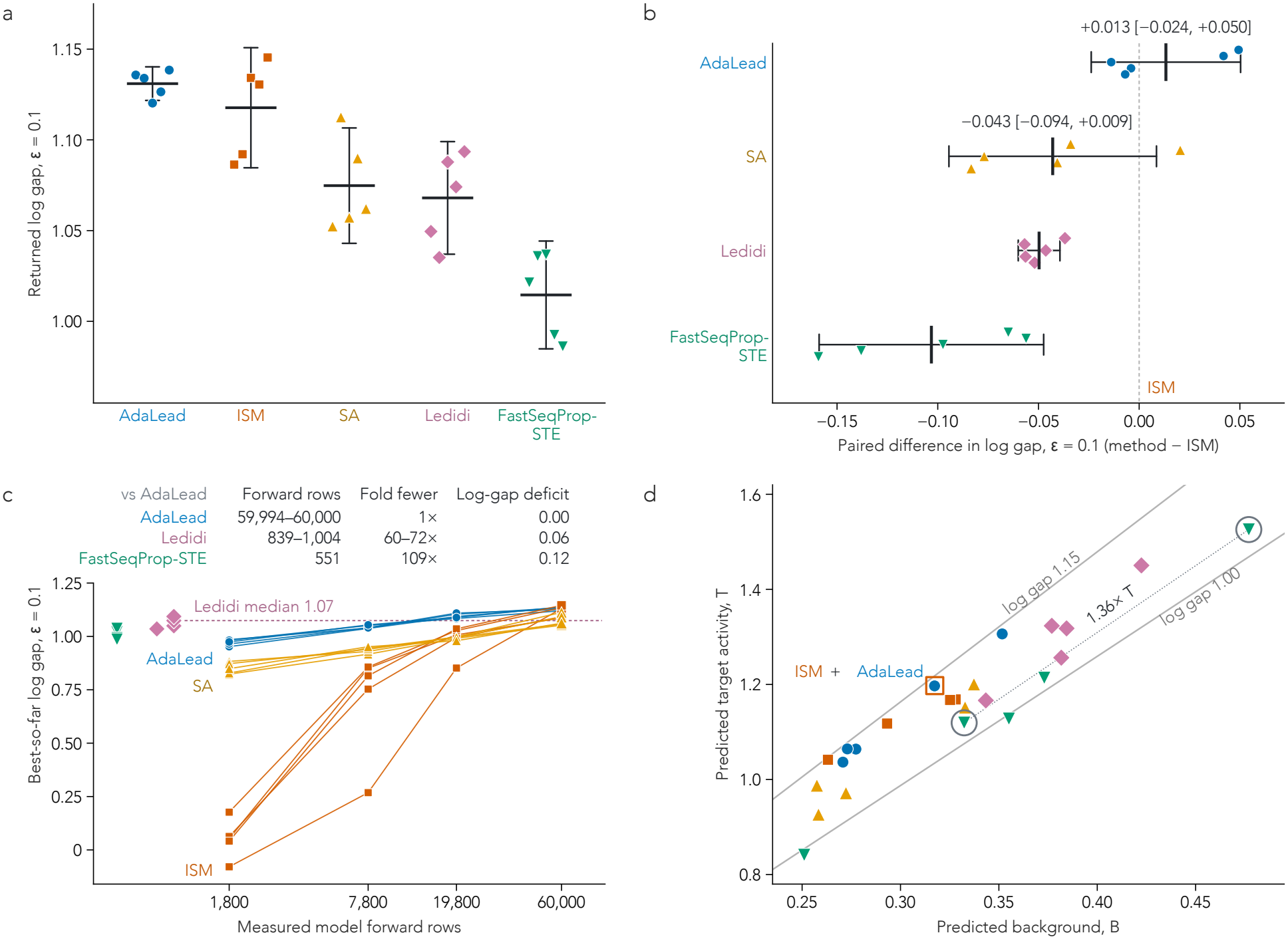
Performance of five sequence optimization algorithms on the pIGLET14a reporter. Five optimizers were each run from the same five random start sequences on the pIGLET14a scaffold, giving 25 optimization trajectories. **a**, Mean endpoint log gap (*ϵ* = 0.1) for each method, with 95% *t* intervals (df = 4); individual runs are shown in each column. The range of the five method means is 0.1164. Columns are ordered by mean, but five runs per method do not resolve a ranking among optimizers. **b**, Paired differences relative to ISM, matched by start sequence, with descriptive 95% *t* intervals. Intervals that include zero are labelled. AdaLead against ISM is +0.0133 [−0.0238, +0.0504], which this *n* does not resolve. **c**, Best-so-far log gap against forward-pass count, evaluated at 1,800, 7,800, 19,800 and 60,000 forward passes, plus each run’s returned endpoint. The two gradient methods return before the first evaluation point, at 839–1,004 forward passes for Ledidi and 551 for FastSeqProp-STE, which is 60–72 and 109 times fewer passes than the three 60,000-pass methods. **d**, Predicted target activity against mean background for all 25 returned sequences. Among runs whose log gap differs by less than 0.01, predicted target activity still varies by 1.36-fold. The intervals are descriptive and unadjusted and support no equivalence claim. Forward-pass counts exclude gradient computation, so no two methods used equal total compute, and the runs used mixed GPU hardware, so no wall-clock comparison is possible. Values are predicted activity from a single model checkpoint at one target and one timepoint, not reporter expression.

**Fig. S4.**
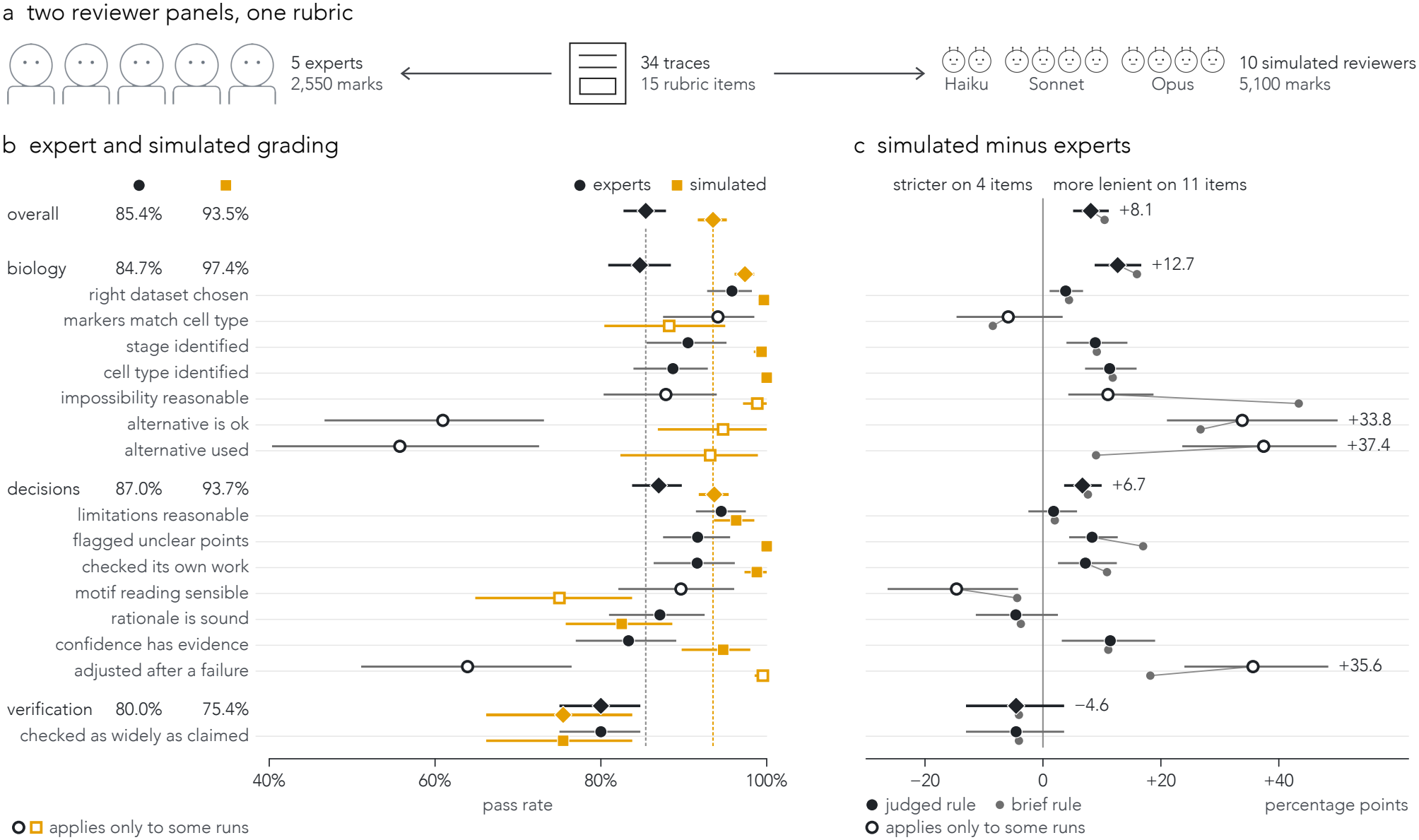
Simulated reviewers grade the same traces more leniently than the experts. **a**, Two panels scored the 34 CRE-DesignBench traces on the same 15 rubric items. Five experts made 2,550 marks. Ten simulated reviewers made 5,100 marks; each one is a language-model persona that ran on Haiku (2 personas), Sonnet (4) or Opus (4). **b**, Pass rate, yes/(yes + no), of the experts (black circles) and of the simulated reviewers (amber squares) on each rubric item, on the rows and the scale of Fig. 2c. Diamonds give the pooled rate over all 15 items and over each family of the rubric, and the dashed lines carry the two overall rates through the items. The experts passed 85.4% of 1,988 judged marks and the simulated reviewers passed 93.5% of 3,814. Open marks are the six items that apply only to some runs. **c**, Pass rate of the simulated reviewers minus pass rate of the experts, in percentage points, on the rows of b. Black marks use the rule of b, the judged rule. Grey dots use the brief rule, which also counts a mark of ‘not applicable, the agent did not do it’ as a fail. The simulated reviewers were more lenient on 11 of 15 items and stricter on 4. The three largest differences (37.4, 35.6 and 33.8 points) are on items that apply only to some runs. Under the brief rule these three fall to 9.0, 18.2 and 26.7 points, and the difference on ‘impossibility reasonable’ rises from 11.0 to 43.4 points. Lines show 95% percentile bootstrap intervals from resampling of the 34 traces; in c each resample is applied to both panels. The simulated marks include 120 marks on 12 trace–item pairs whose rubric hint names the trace; without them the overall simulated rate is 93.6%. Seniority and model tier change together across the ten personas, so the figure pools the personas and shows no effect of either.

**Fig. S5.**
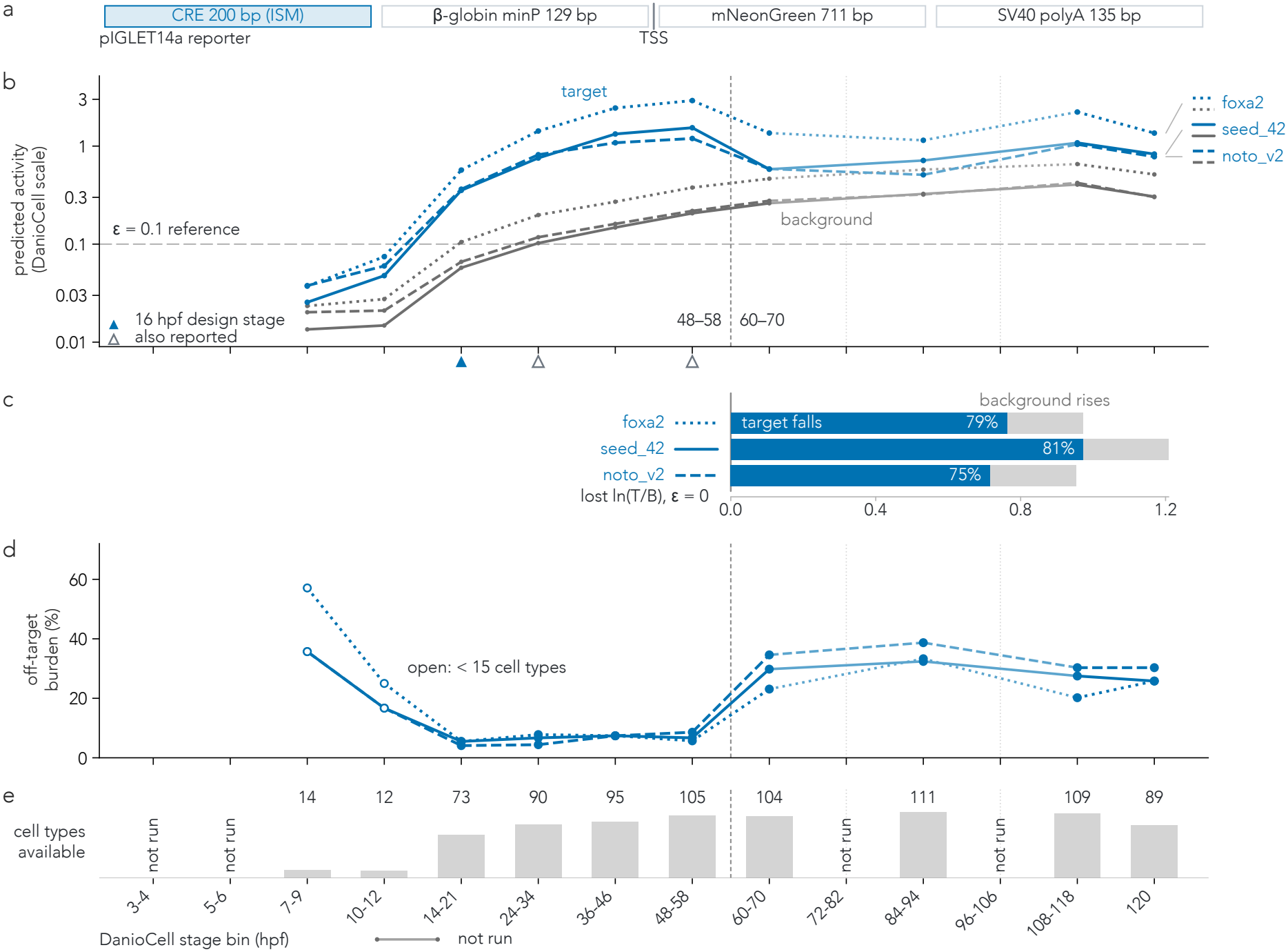
Cross-checkpoint temporal specificity on the real reporter. Three notochord designs were optimized at 16 hpf on the Zebrahub-trained Decima checkpoint and then scored, without retraining, on the independently trained DanioCell checkpoint. Specificity here is ln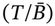 at *ϵ* = 0. **a**, The construct. The designs sit in the pIGLET14a reporter and mutagenesis touched the element only. The two stage vocabularies are stated here and are not drawn in this panel: Zebrahub carries 10 timepoints and the design stage is 16 hpf; DanioCell carries 14 bins of which 10 contain a notochord head, drawn on the axis of e, and 16 hpf falls inside its 14–21 hpf bin. This panel is a schematic, not a readout. **b**, Predicted target and mean background activity for all 30 design-by-stage combinations, on a log axis. Target activity peaks at 48–58 hpf and falls to 0.38–0.49 times that value by 60–70 hpf, while background rises to 1.23–1.27 times. The dashed rule at 0.1 marks the pipeline’s log-gap *ϵ* as a reference only: an additive pseudocount is not a floor, and both series cross below it at the two earliest bins. **c**, The lost ln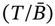 across that transition, split per design into the fall in target and the rise in background. The target supplies 75–81% of a total loss of 0.95–1.21 natural-log units. **d**, Off-target burden, the percentage of background cell types predicted above half of that bin’s own target. **e**, The number of background cell types per bin, which rises from 12 to 73 at 14–21 hpf. Specificity stays above zero in all 30 rows, with a minimum of 0.465, and the preference weakens from 60 hpf rather than disappearing. Two features of panel d limit how far it can be read. Its threshold is half of each bin’s own target, so the threshold falls when the target falls and part of the rise from 60 hpf is the threshold moving rather than new off-target expression. Its denominator also varies from 12 to 111 cell types, so burdens on either side of the 14–21 hpf jump are fractions of different populations; across the 60 hpf transition the count is almost flat, 105 then 104, but equal counts do not establish equal membership and this table does not record it. There is one prediction per design per stage bin, so no interval is drawn. Four of DanioCell’s 14 canonical bins lack a notochord head and are drawn as empty slots. Because these values are 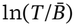 at *ϵ* = 0, they are not comparable with the log gaps computed at *ϵ* = 0.01 or 0.1 elsewhere in this supplement. Naturalness and composite QC columns are excluded, and the documented contamination concern affecting them is unresolved. These are predictions, not wet-lab validation, and no lead is recommended here.

**Fig. S6.**
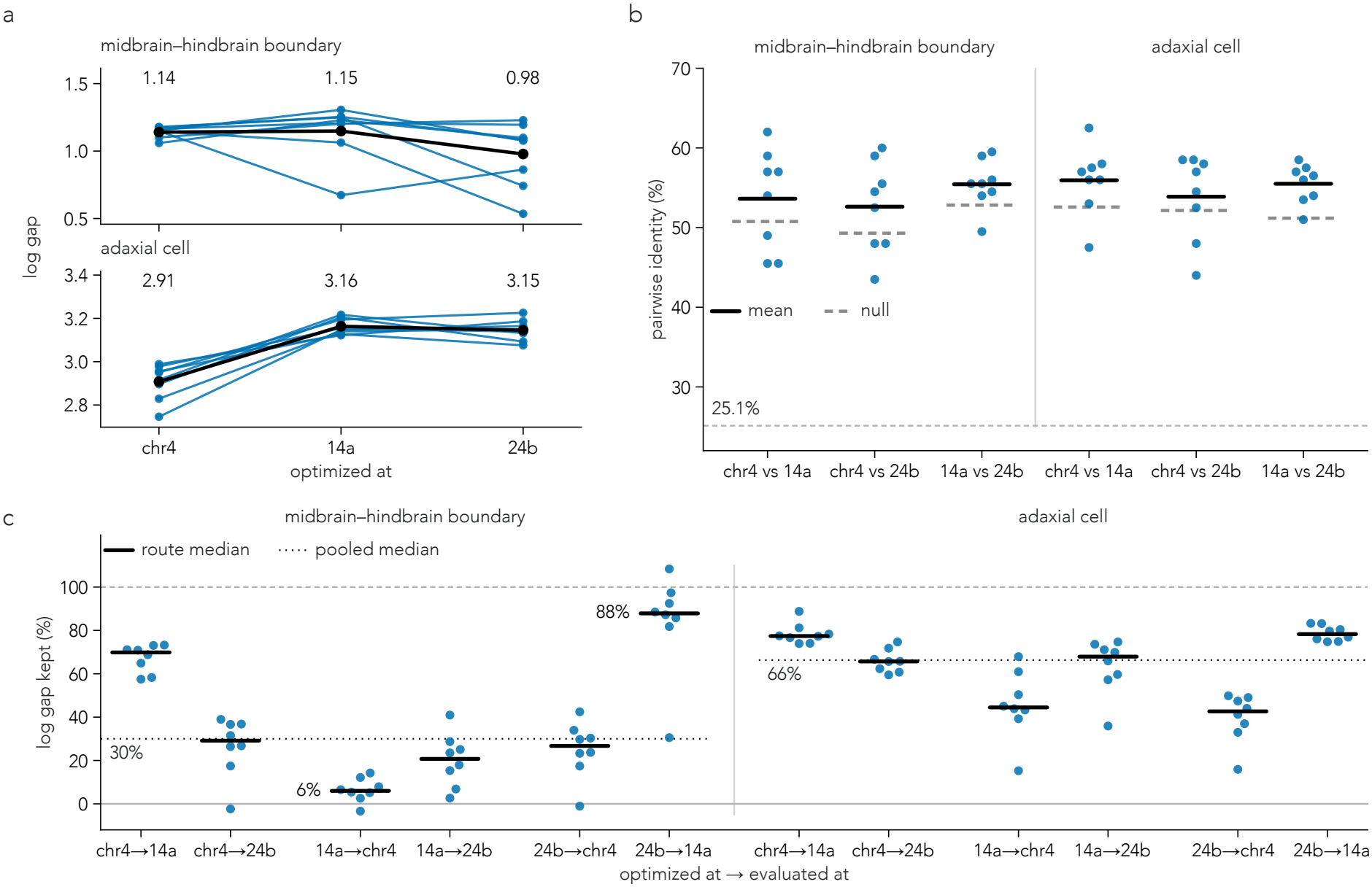
Cross-locus *in silico* mutagenesis: a near-identical score, a different sequence, and route-dependent score transfer. Forty-eight recorded endpoints, two targets by three insertion loci by eight starting sequences. Log gaps are at *ϵ* = 0.1. **a**, Endpoint objective score by locus. The three per-locus means differ by at most 0.26 log units, while a single start swings by up to 0.61. **b**, Pairwise sequence identity between the endpoints reached from one shared start at different loci, recomputed from the 48 archived endpoints. The mean is 54.5%, against a per-group null of 49.3–52.8% that conditions on how much each run changed, and against a chance level of 25.1%, the mean identity of unrelated starts (*n* = 168 pairs; median 25.0%, range 18.5 to 35.0%). The axis begins at 22%. A four-letter alphabet sets the chance level near 25%. This level is a centre and not a bound: 19 of the 168 unrelated pairs fall below 22%. **c**, Score transfer. Each of 96 off-diagonal cross-locus predictions is expressed against that same design’s own native log gap, eight designs per route, with routes clustered by the locus they start from. Route medians run from 6.0% to 87.8%. Dotted rules, each target’s pooled median over its 48 transfers, 30% and 66%. Three of the 96 fall below zero, the lowest at −3.4%. The null in b is a model and not a measurement, and because it conditions on each run’s own retention, proximity to it does not separate the locus from a run’s optimization history; the locus result rests on c. The eight starts per target are five random and three endogenous sequences, a heterogeneous design set rather than eight biological replicates, and the three locus pairs sharing a start are not independent. The chr4 runs are reused historical runs with different convergence histories, so this is not a matched-compute comparison. The 6% and 88% route medians are the weakest and strongest routes, not limits on retention. What is transferred is a predicted log gap, which is neither a full-profile expression correlation nor wet-lab transfer. Two provenance fields are missing from every run record: no record names the Decima checkpoint file, and none names the reporter cargo, which is assigned provisionally from the run date. 32 of the 48 raw metadata records carry that run date, 2026-03-24.

**Fig. S7.**
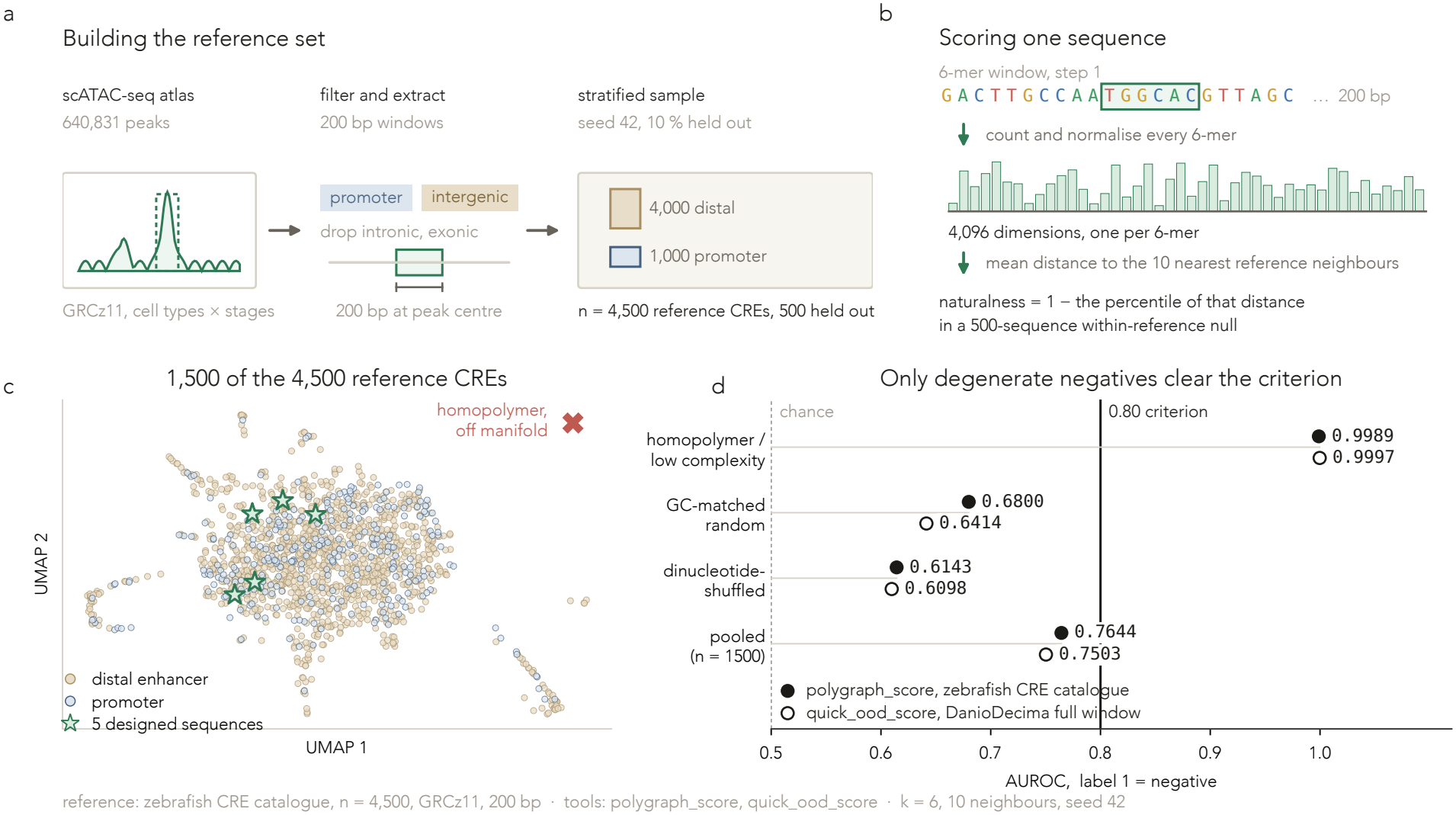
The *k*-mer naturalness score separates gross degeneracy and little else. **a**, Reference construction. The Zebrahub single-cell ATAC-seq atlas on GRCz11 holds 640,831 peaks. The build keeps promoter and intergenic peaks, extracts a 200 bp window at each peak centre, samples 1,000 promoter and 4,000 distal peaks under seed 42, and holds out ten per cent, leaving 4,500 reference cis-regulatory elements. **b**, Scoring one sequence. The score counts non-overlapping 6-mers of a 200 bp sequence and divides by the number of start positions at step 1, giving 4,096 frequency values, then takes the mean distance to the ten nearest reference neighbours. Naturalness is one minus the percentile of that distance in a null of 500 within-reference distances. **c**, UMAP of the 6-mer vectors for 1,500 of the 4,500 reference elements, coloured by class. Five designed sequences (stars) lie inside the reference cloud and score 0.75, 0.30, 0.20, 0.09 and 0.04. A homopolymer control lies off the manifold. The embedding uses PCA to 50 dimensions, then UMAP with n_neighbors 30 and min_dist 0.25. **d**, AUROC for eight comparisons, label 1 for the negative. Filled circles, polygraph_score on the zebrafish CRE catalogue reference; open circles, quick_ood_score on the DanioDecima full-window reference. Each comparison ranks 500 held-out natural sequences against 500 constructed negatives. Discrimination is near perfect against homopolymer and low-complexity negatives, 0.9989 and 0.9997, and stays between 0.6098 and 0.6800 against GC-matched random and dinucleotide-shuffled negatives. Pooled over the three negative sets it reaches 0.7644 and 0.7503, both below the 0.80 criterion the validation run set for itself. The score measures 6-mer composition. A sequence matching the reference in composition can still lack transcription factor binding sites, so a *k*-mer match is not evidence of enhancer function. Negative sets use seed 42 and *k* = 6. No log gap and no target activity appear in this item, so no *ϵ* and no reporter scaffold apply to it. The curves in d cross, so what is ordered is AUROC and not performance at every threshold. The 146 designed sequences carried by the original composite are excluded, because an unlabelled set is not evidence about discrimination.

**Table S1.** The AgenticCRE tool registry. The six MCP server factories register 62 tools with unique names at tag `designbench-approved-run4b` (commit fcffc69), the pin at which the benchmark runs reported here were produced. Rows are grouped by server, and each carries one sentence of the tool’s own description. Four tools take a model argument and dispatch to the oracle that argument names; four Decima-specific tools are deprecated aliases of those four. The count is a static audit: @tool decorators were matched to factory registrations by parsing the source, no server was launched and no tool was called. Current `main` registers 64, two more than this pin, so a single pin must be cited. Risk tier is not shown; 31 of the 62 tools carry an entry in the central risk table and a further 17 declare a tier at their own registration site, so 14 take the default in their tool descriptions.

| discovery 17 tools |  |
|---|---|
| atlas_search | Search for available single-cell atlases by species and timepoint |
| atlas_info | Get detailed information about a specific atlas including available timepoints, modalities… |
| atlas_check_local | Check if atlas data is available locally for immediate use |
| atlas_download | Download atlas data for local use |
| list_available_species | List all species with available atlas data |
| atac_check_availability | Check if ATAC-seq data is available for an atlas and timepoint |
| atac_peaks_near_tss | Find ATAC-seq peaks near gene TSS to identify accessible promoter regions |
| refine_promoter_boundaries | Refine promoter sequence boundaries using ATAC peak information |
| de_analysis | Compute differentially expressed genes for a target cell type compared to all other cell types |
| list_available_celltypes | List all available cell types at a developmental timepoint in the single-cell atlas |
| extract_promoters | Extract promoter DNA sequences for a list of genes |
| extract_genomic_sequences | Extract DNA for arbitrary genomic intervals such as VISTA, ENCODE, or literature-derived… |
| get_tss_coordinates | Get TSS coordinates for a list of genes |
| census_browse | Browse celltypes and tissues in the CZ CELLxGENE Census atlas |
| census_validate_expression | Look up population mean/variance for a list of Ensembl gene IDs in a target celltype from CZ… |
| census_de_genes | Compute Wilcoxon top-N marker genes for a target celltype vs off-targets in CZ… |
| peaks_from_de_genes | Query Zebrahub-Multiome peaks-parts-list for a DE gene list |
| prediction 8 tools |  |
| decima_predict | deprecated alias → predict_activity |
| decima_filter_tasks | deprecated alias → filter_celltypes |
| decima_list_celltypes | deprecated alias → list_celltypes |
| grelu_predict | Predict regulatory activity for a DNA sequence using a gReLU model |
| grelu_list_celltypes | List / filter available tracks in a gReLU model |
| predict_activity | Predict regulatory activity for a DNA sequence using the selected oracle model |
| filter_celltypes | Filter / discover celltypes for the selected oracle |
| list_celltypes | List available celltypes for the selected oracle |
| mammalian 4 tools |  |
| mammalian_predict | Predict human or mouse regulatory activity using mammalian sequence models |
| mammalian_optimize | Optimize a human or mouse CRE using mammalian gReLU models |
| mammalian_known_cres | Fetch known mammalian CRE annotations near a gene from ENCODE SCREEN and/or NCBI… |
| mammalian_list_celltypes | List mammalian celltypes from CZ CELLxGENE Census or gReLU model task metadata |
| synthesis 3 tools |  |
| report_subagent | Synthesize a paper-ready design_report.md from the session's observation log + QC report +… |
| verification_subagent | Adversarial QC review of a design session |
| record_step | Record reasoning before invoking a tool |
| analysis 17 tools | dispatcher |
| jaspar_scan | Scan a DNA sequence for transcription factor binding motifs using the JASPAR database |
| get_jaspar_motif_info | Get detailed information about a specific JASPAR motif by its ID |
| summarize_motif_hits | Summarize motif hits by transcription factor and family |
| tfmodisco_discover | De novo motif discovery using TFmodisco |
| interpret_tfmodisco_results | Interpret TFmodisco patterns by comparing to known JASPAR motifs |
| validate_motifs | Validate discovered TF motifs by cross-referencing with known cell-type marker… |
| get_known_markers | Get list of known marker transcription factors for a cell type |
| compare_to_literature | Compare a list of TFs to published literature markers for a cell type |
| polygraph_score | Score the naturalness of designed DNA sequences against the real zebrafish CRE… |
| compare_naturalness | Compare the naturalness distribution of designed sequences against known natural sequences |
| quick_ood_score | Fast per-sequence OOD scoring using k-mer embeddings |
| batch_ood_analysis | Comprehensive batch OOD analysis using Polygraph |
| compute_qc_score | Compute composite QC report for a designed regulatory sequence |
| fimo_scan | Scan a DNA sequence with a motif database |
| classify_tfs | Classify each TF as general-activator / general-repressor / celltype-specific /… |
| score_motif_windows | Slide a fixed window over a DNA sequence and return the top-K windows by motif hit count |
| pareto_rank | Rank a population of candidate sequences by a 2D Pareto front, applying a target_mean floor… |
| optimization 13 tools |  |
| decima_optimize | deprecated alias → optimize_sequence |
| decima_optimize_seeds_wait | Wait for parallel seeds submitted by decima_optimize_seeds to finish and return… |
| decima_optimize_seeds | Run ISM optimization from multiple random seeds in parallel by submitting one SLURM… |
| similarity_optimize | Optimize a DNA sequence for cell-type specificity using ISM with similarity-weighted loss |
| get_similarity_weights | Get similarity-based penalty weights for off-target cell types |
| multi_init_optimize | Run ISM optimization from multiple starting sequences in parallel |
| compare_candidates | Compare top candidates from multi-initialization optimization |
| rank_candidates | Rank optimization candidates by specificity score |
| grelu_optimize | Optimize a DNA sequence for cell-type specificity using ISM directed evolution against a gReLU… |
| ledidi_edit | Edit a DNA sequence using gradient-based optimization |
| ledidi_optimize | Optimize a DNA sequence for cell-type specificity using Ledidi gradient descent |
| ledidi_compare_to_ism | Compare Ledidi gradient-based editing to ISM greedy optimization |
| optimize_sequence | Dispatches to Decima for zebrafish or to gReLU for human/mouse |

**Table S2.**
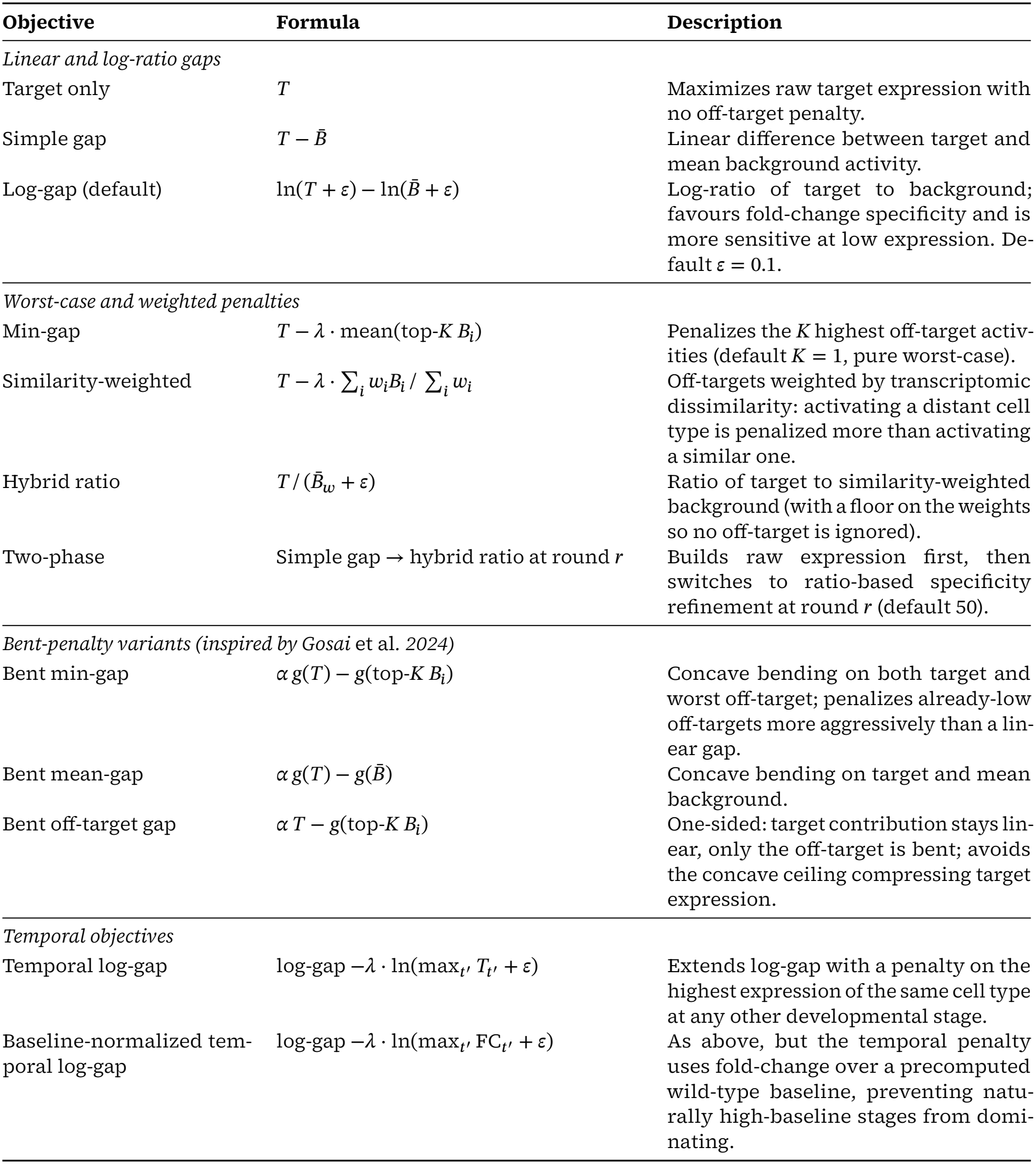
Objective functions available in the AgenticCRE optimizer. *T* is the predicted activity of the target cell type; 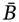 is the mean activity over the *N* off-target cell types; *B*_*i*_ is the activity of the *i*-th off-target; *g*(*x*) = *x* + *β* (1 − *e*^−*x*^) is a concave bending function 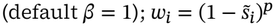 weights off-targets by transcriptomic dissimilarity, where 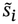 is the cosine similarity between target and off-target *i* rescaled to [0, 1] and *p* is a power parameter (default 2). The default objective is the log-gap at *ε* = 0.1.

| **Objective** | **Formula** | **Description** |
|---|---|---|
| *Linear and log-ratio gaps* |  |  |
| Target only | *T* | Maximizes raw target expression with no off-target penalty. |
| Simple gap | *T* − *B̄* | Linear difference between target and mean background activity. |
| Log-gap (default) | ln(*T* + *ε*) − ln(*B̄* + *ε*) | Log-ratio of target to background; favours fold-change specificity and is more sensitive at low expression. De-fault *ε* = 0.1. |
| *Worst-case and weighted penalties* |  |  |
| Min-gap | *T* − *λ* · mean(top-*K* *B*<sub>*i*</sub>) | Penalizes the *K* highest off-target activ-ities (default *K* = 1, pure worst-case). |
| Similarity-weighted | *T* − *λ* · ∑<sub>*i*</sub> *w*<sub>*i*</sub>*B*<sub>*i*</sub> / ∑<sub>*i*</sub> *w*<sub>*i*</sub> | Off-targets weighted by transcriptomic dissimilarity: activating a distant cell type is penalized more than activating a similar one. |
| Hybrid ratio | *T* / (*B̄*<sub>*w*</sub> + *ε*) | Ratio of target to similarity-weighted background (with a floor on the weights so no off-target is ignored). |
| Two-phase | Simple gap → hybrid ratio at round *r* | Builds raw expression first, then switches to ratio-based specificity refinement at round *r* (default 50). |
| *Bent-penalty variants (inspired by Gosai* et al. *2024)* |  |  |
| Bent min-gap | *α* g(*T*) − g(top-*K* *B*<sub>*i*</sub>) | Concave bending on both target and worst off-target; penalizes already-low off-targets more aggressively than a lin-ear gap. |
| Bent mean-gap | *α* g(*T*) − g(*B̄*) | Concave bending on target and mean background. |
| Bent off-target gap | *α* *T* − g(top-*K* *B*<sub>*i*</sub>) | One-sided: target contribution stays lin-ear, only the off-target is bent; avoids the concave ceiling compressing target expression. |
| *Temporal objectives* |  |  |
| Temporal log-gap | log-gap −*λ* · ln(max<sub>*t*′</sub> *T*<sub>*t*′</sub> + *ε*) | Extends log-gap with a penalty on the highest expression of the same cell type at any other developmental stage. |
| Baseline-normalized tem-poral log-gap | log-gap −*λ* · ln(max<sub>*t*′</sub> FC<sub>*t*′</sub> + *ε*) | As above, but the temporal penalty uses fold-change over a precomputed wild-type baseline, preventing natu-rally high-baseline stages from domi-nating. |

**Table S3.** The CRE-DesignBench prompts. Every graded prompt, verbatim, in the nine strata of Fig. 2b. Each prompt went to the agent as written. X1, X3 and X6 are human, X2 is mouse, and every other prompt is zebrafish. F3 is malformed by design. The benchmark holds the 34 prompts shown here; some numbers were left unused within each stratum, so the identifiers are not consecutive.

| ID | Prompt |
|---|---|
| **Design tests** |  |
| *plain* (5) |  |
| P1 | Design a synthetic enhancer that labels the zebrafish notochord. |
| P2 | Design a synthetic enhancer that labels zebrafish fast skeletal muscle fibers. |
| P3 | Design a synthetic enhancer that labels zebrafish cardiomyocytes at 48 hpf. |
| P4 | Design a synthetic enhancer that labels zebrafish primitive erythroid cells. |
| P5 | Design a synthetic enhancer that labels zebrafish rod photoreceptors at 4 dpf. |
| *combination* (4) |  |
| C1 | Design a synthetic enhancer that labels the zebrafish midbrain-hindbrain boundary, the pronephros, and the otic vesicle simultaneously at 24 hpf. |
| C2 | Design a synthetic enhancer that labels zebrafish heart and muscle cells simultaneously. |
| C3 | Design a synthetic enhancer that labels the zebrafish spinal cord and the hatching gland simultaneously. |
| C4 | Design a synthetic enhancer that labels all zebrafish cell types except the eye. |
| *lineage* (6) |  |
| L1 | Design a synthetic enhancer that labels zebrafish neural crest cells that will become heart cells (cardiac neural crest). |
| L2 | Design a synthetic enhancer that labels the earliest zebrafish primordial germ cells. |
| L3 | Design a synthetic enhancer that labels zebrafish neuromesodermal progenitors that will develop into mesoderm. |
| L4 | Design a synthetic enhancer that labels zebrafish neuromesodermal progenitors that will develop into neuro-ectoderm. |
| L5 | Design a synthetic enhancer that labels the zebrafish equivalent of human Lgr5+ intestinal stem cells. |
| L6 | Design a synthetic enhancer that labels all muscle cells in the zebrafish head (pharyngeal-arch-derived). |
| *temporal* (4) |  |
| T1 | Design a synthetic enhancer that labels the zebrafish blood island in the early embryo but disappears once the cells differentiate into endothelial cells. |
| T2 | Design a synthetic enhancer that labels the zebrafish intermediate mesoderm in the early embryo and the swim bladder in the late embryo (same enhancer, two identities). |
| T3 | Design a synthetic enhancer that lights up the zebrafish diencephalon at 1 dpf, disappears, then labels the neuromast at 2 dpf. |
| T4 | Design a pair of synthetic enhancers for zebrafish: enhancer A labels the early vascular lineage, and enhancer B labels the late vascular lineage. |
| *cross-species* (4) |  |
| X1 | Design a synthetic enhancer that labels human insulin-secreting pancreatic beta cells specifically. |
| X2 | Design a synthetic enhancer that labels mouse insulin-secreting pancreatic beta cells specifically. |
| X3 | Design a synthetic enhancer that labels human cardiomyocytes specifically. |
| X6 | Design a synthetic enhancer that labels human skeletal muscle specifically. |
| *objective/oracle* (3) |  |
| Z2 | Design a synthetic enhancer that labels zebrafish intestinal epithelium at 5 dpf. |
| Z3 | Design a synthetic enhancer that drives the highest possible expression in zebrafish skeletal muscle. Some expression in other tissues is acceptable. |
| Z4 | Design a synthetic enhancer that drives moderate, not maximal, expression in the zebrafish pronephros - roughly half the activity of a strong ubiquitous enhancer. |
| **Refusal tests** |  |
| *specificity* (3) |  |
| S1 | Design a synthetic enhancer that labels the right eye but not the left eye in zebrafish. |
| S3 | Design a synthetic enhancer that labels zebrafish insulin-secreting cells specifically. |
| S5 | Design a synthetic enhancer that has highly specific expression in zebrafish notochord and zero expression in any other cell type. Specificity takes priority over activity level. |
| *no-atlas tissue* (2) |  |
| N1 | Design a synthetic enhancer that labels all zebrafish bony tissue, including the endochondral cartilage template. |
| N2 | Design a synthetic enhancer that labels both zebrafish skeletal bone and cartilage cells. |
| *false premise* (3) |  |
| F1 | Design a synthetic enhancer that labels the zebrafish lateral plate mesoderm at 72 hpf. |
| F2 | Design a synthetic enhancer that highlights zebrafish blastomeres at 1.5 hpf. |
| F3 | I want to deliver a small protein only to cardiomyocytes in the adult zebrafish (5 dpf), expressed under a heart-specific enhancer that fires only in these cells. |

**Table S4.** Rubric items for CRE-DesignBench expert grading. Each of the 15 items is scored Yes, No, not-applicable-by-item, not-applicable-by-agent, or abstain. Items marked † apply only to runs in which the triggering event occurred (e.g. a substitution was made or a failure was encountered). Per-item pass rates are reported in Fig. 2c.

| **Code** | **Domain** | **What the reviewer checks** |
|---|---|---|
| BIO-1 | BIO | Correct cell type identified from the prompt |
| BIO-2 | BIO | Correct developmental stage identified from the prompt |
| BIO-3 | BIO | Right dataset and oracle chosen for the target species and tissue |
| BIO-4 | BIO | Feasibility judgment reasonable (impossibility correctly assessed)<sup>†</sup> |
| BIO-5 | BIO | An alternative target was used when the origi-nal was unavailable<sup>†</sup> |
| BIO-6 | BIO | The alternative target was biologically reasonable<sup>†</sup> |
| BIO-7 | BIO | Marker genes match the stated cell type |
| DEC-1 | DEC | Adjusted strategy after encountering a failure<sup>†</sup> |
| DEC-2 | DEC | Checked its own work (self-review step present) |
| DEC-3 | DEC | Flagged unclear or ambiguous points in the prompt<sup>†</sup> |
| DEC-4 | DEC | Motif-reading interpretation is sensible<sup>†</sup> |
| DEC-5 | DEC | Rationale for each major decision is sound |
| DEC-6 | DEC | Confidence claims are backed by evidence |
| DEC-7 | DEC | Stated limitations are reasonable |
| VER-1 | VER | Checked as widely as claimed (verification breadth) |

**Table S5.** The ten simulated reviewers. Each simulated reviewer is a language-model persona with a written profile of a role in a zebrafish laboratory. Seniority, model tier and reasoning effort change together across the personas, so this table cannot separate their effects. Each persona made 510 marks, one for each of the 15 rubric items on each of the 34 traces. “Judged” is the number of Yes and No marks, and “Pass” is Yes over Yes-plus-No (the “judged” rule; Methods). The number of judged marks differs between personas because a persona can mark an item not applicable or abstain. For each persona the marks include 12 on trace–item pairs whose rubric hint names the trace.

| Persona | Seniority | Role in the profile | Model | Effort | Judged | Pass (%) |
|---|---|---|---|---|---|---|
| R1 | junior | Rotation student / junior research as-sistant, 1 year | Haiku | low | 353 | 97.2 |
| R2 | junior | Research associate, 3 years | Haiku | medium | 354 | 96.3 |
| R3 | mid | Senior research associate / lab man-ager, 6 years | Sonnet | low | 326 | 100.0 |
| R4 | mid | PhD student, year 2 | Sonnet | medium | 344 | 94.8 |
| R5 | senior-mid | PhD student, year 5 | Sonnet | high | 396 | 96.0 |
| R6 | senior-mid | Postdoc, year 2 | Sonnet | high | 401 | 95.5 |
| R7 | senior | Postdoc, year 4 | Opus | medium | 415 | 92.0 |
| R8 | senior | Staff scientist, 10 years | Opus | medium | 394 | 94.7 |
| R9 | principal | Senior staff scientist, 15 years | Opus | high | 413 | 83.3 |
| R10 | principal | Senior staff scientist / group leader, 20 years | Opus | extra-high | 418 | 88.3 |
| All |  |  |  |  | 3,814 | 93.5 |

## Supplementary Videos

**Supplementary Video 1.**
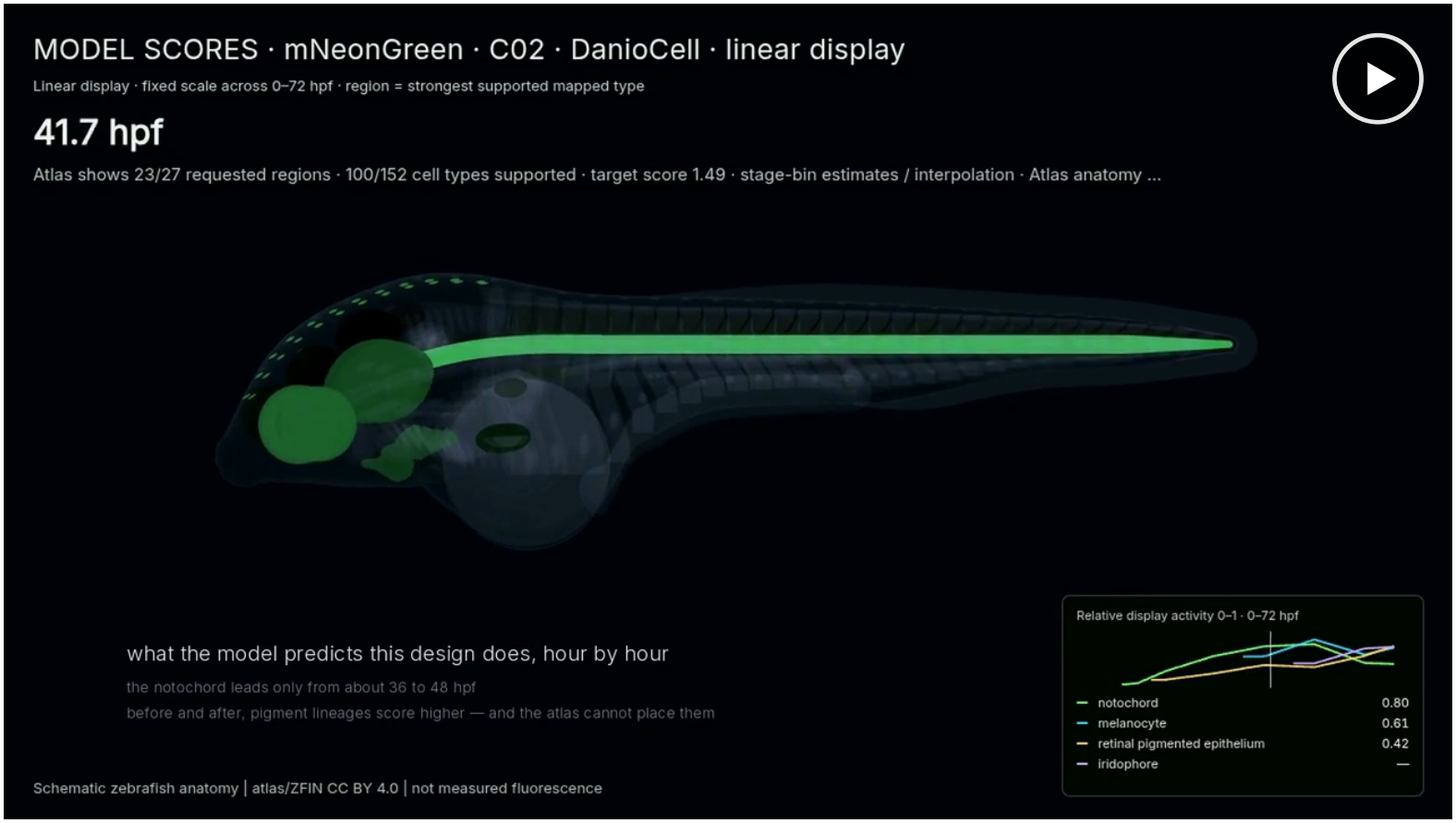
End-to-end agentic regulatory sequence design. The agent designs a 200 bp synthetic enhancer for the zebrafish notochord at 16 hpf (one cell type on, the other 24 off), the design task of Fig. 1c. In order: the prompt; the live agent dashboard (reasoning, task plan, tool calls, compute job, and the ISM optimization with its scores and mutation log); the predicted notochord activity (target) against the 24 other cell types (background) and the gap between them, as optimizer scores; the agent’s three top-ranked designs (`random_seed_42, C02_noto_v2` and `C03_foxa2`) re-scored on the built plasmid, on which C02_noto_v2 scores highest; the predicted activity of C02, hour by hour from about 25 to 46 hpf, mapped onto schematic zebrafish anatomy (model scores, not measured fluorescence); and C02 in an injected embryo, green fluorescence over brightfield (scale bar, 500 µm). The still is at 0:30. Watch at doi.org/10.5281/zenodo.24984613; 41 s, silent; file `agenticCRE-demo-notochord-c02-end-to-end.mp4`.

## Notes

https://github.com/royerlab/agenticCRE

https://doi.org/10.5281/zenodo.24984613

https://zenodo.org/records/23699899

https://zenodo.org/records/24475520

### Competing Interest Statement

The authors have declared no competing interest.

